# Mapping the geometry of neuron function in primary visual cortex using computational barcodes

**DOI:** 10.64898/2026.12.29.777369

**Authors:** Isabel S. Fernandez, Ján Antolík, Daniel A. Butts

## Abstract

The visual system processes stimuli using large neural populations spread across many cortical areas, making it difficult to determine the role of any given neuron in such distributed computations. Most descriptions of visual neuron function are based on the concept of feature detection, where a neuron’s activity signals the presence of its preferred feature(s). We instead propose basing a description of neuron function directly on the visual computation that it performs, using computational barcoding. This approach leverages the success of large data-driven Deep Neural Networks (DNN) in predicting responses of large populations of neurons to arbitrary stimuli: thus, collectively capturing all their computations. The individual units within the DNN thus can be thought of as a nonlinear computational basis that spans all the computations of a given area, and a given neuron’s barcode corresponds to its specific linear weights over this shared basis. Here, we first demonstrate and validate this approach against synthetic data from a simulated V1 spiking network model that provides fully observable ground truth. We find that, with an appropriate choice of metric, barcodes reveal the true functional geometry of the neural population, with the DNN architecture playing a substantial role in shaping this geometry. We then apply this approach on real V1 data, which reveals relationships between neurons relating to computational hierarchy. These results thus demonstrate a more robust, general means to characterize neural function and attach the anatomy and physiology of neurons in the visual cortex to their role in global visual function.

## INTRODUCTION

Visual processing in the primate cortex is distributed across hundreds of millions of neurons that comprise roughly one-third of the entire neocortex. Given this scale, determining the contribution of any single neurons to distributed visual computations seems a daunting task. And yet, such an understanding is essential for linking visual function to the highly specific structure of the visual cortex and its component neurons and neural mechanisms. For example, primary visual cortex (V1) is one of the most studied areas of the brain, and its diversity of cell types, anatomical connectivity, and neurophysiology is regularly taught in introductory neuroscience classes. Even so, the well-known mechanisms of V1 are difficult to connect to its global function, since successes with artificial neural networks has shown that large neural networks can achieve the same global task performance under strikingly different computational constraints [1–7].

The classical view of an individual visual neuron function is that it signals the presence of its preferred “feature”. This idea is embodied by the linear-nonlinear (LN) model, which predicts neuronal activity as the degree to which the stimulus matches the linear receptive field. This idea has, in large part, become baked-in to our understanding of visual neurons due to the success of linear models in describing the early stages of visual processing [8, 9], and as a result, has been generalized across the visual system by abstracting the concept of visual features. For example, V1 complex cells are described using the “Energy Model” [10], which extract spatiotemporal power; V4 is classically viewed as extracting “shapes” [11, 12]; and areas of IT are defined by sensitivity to objects [13]. More recently, in the context of deep-neural network analysis, these views have evolved to concepts like a neuron’s “most-exciting image(s)” [14–20]. In all cases, the resulting features or feature spaces become a proxy for the role of that neuron in processing, *i.e.*, to detect these features.

However, feature detection does not cover the complexities of neural selectivity revealed by more recent data-driven modeling approaches. For instance, while classical models of visual neurons focused on identifying a single feature that drives a neuron, it is clear that many receptive fields or “filters” are necessary to predict neuron responses in the context of more general stimuli (such as natural stimuli), even in areas as early as V1 [21, 22]. In such models, the signals from these filters can have a variety of interactions that can be additive, multiplicative such as normalization [23, 24], or more complex [25, 26] – which are not specified by stimulus feature preference alone. This problem becomes more acute in higher visual cortical areas, where predictive models require more complex computations to specify [27, 28] and abstract feature selectivity is only available on population level [13].

Here, we explore an alternative concept of individual neuron contributions to population-level visual processing based on *computation*: defined as the mathematical transform between stimulus (input) and a neuron’s response (output). This is inclusive of, but significantly more general than, feature detection, because – even with a feature-based description – it also intrinsically includes how features of interest are combined [25, 26]. The challenge in doing this has always been that such computations are abstract functions in high-dimensional space and not meaningful or interpretable by themselves [29]. However, a solution to this is provided by analyses of data-driven deep neural networks (DNNs) that can simultaneously predict responses of large neuron populations, also called “foundation models” [4]. The components of these models represent the set of visual computations performed over the whole population and thus provide a nonlinear computational basis to describe each neuron’s individual computation [4, 30–33]. Consequently, each neuron’s specific readout weights – what we call it’s “computational barcode” – over this nonlinear basis result in an identifier of the computations needed to generate a neuron’s response. The resulting set of computational barcodes provides a means to understand how individual neuron computations relate to each other and to larger global computations without needing to interpret these computations directly. As foundational models become more successful at describing larger populations across more visual areas, such methods should not only characterize the role of individual neurons within their local brain area but also illuminate how different brain areas contribute to the large-scale computations underlying visual processing more broadly.

The main contribution in this paper is to evaluate whether computational barcodes can meaningfully characterize neurons within a visual neuron population, as well as hone the approach and analyses to best achieve this. To do this, we use a large synthetic dataset generated from a large-scale spiking neural network model with biologically realistic connectivity and cell types that can reproduce many known classical and extra-classical properties [34–36]. Because the resulting data is generated by known circuitry, it allows us to validate computational barcodes as a method for representing cell function and assess the extent to which barcodes capture the computational landscape of the simulation. Crucially, the simulated data is structured such that data-driven DNN models can be trained in the same manner as real neural recordings, ensuring that our validation is directly applicable to analyses on real data.

After demonstrating our methods and testing them on this synthetic data, we then introduce methods to analyze the resulting barcode space geometrically, finding interpretable axes that can be related to concrete neural properties. We then demonstrated how these successes depend on anatomical and physiological constraints that we introduced to our DNN. Finally, we validate the generalizability of our approach on in-vivo macaque V1 recordings.

## RESULTS

### Simulated cat V1 recordings allows for computational validation of the barcodes

One of the challenges in evaluating interpretable models of neurophysiological data is the lack of ground truth. While there are identified visual areas, layers, and cell types, it is not known the degree to which anatomical or genetic specifications dominate the specific circuits – and ultimately the computations – that they are a part of. Here, we use a dataset generated from a biophysical simulation of cat primary visual cortex (V1) that incorporates known anatomy and physiology of V1. Previous work optimized this simulation to reproduce a range of classical response properties in the context of drifting gratings, masked gratings, and naturalistic movies, including contrast-invariant orientation tuning, size tuning, stimulus-dependent firing precision, and a realistic distribution of simple and complex receptive fields [35]. Importantly for our purposes, the simulation has four cortical computational classes distinguished by their layer membership and cell type. This allows the simulated neurophysiology to be used to validate and optimize the computational barcode approach to identify these known computational classes.

In the simulation, each computational class is defined by distinct connectivity within the circuit (Fig. 1A), resulting in each neuron’s spike train derived from one of four types of computations. The entire simulation is composed of 108,150 integrate-and-fire neurons spanning the lateral geniculate nucleus (LGN) and layers 4 and 2/3 of V1. Layer 4 neurons, the first stage of V1 processing, have afferent connections that are stochastically sampled from LGN ON and OFF cells, as well as intra-laminar connections with push-pull organization. Layer 2/3 neurons receive feedforward input from layer 4 and recurrent connections with distance- and orientation-dependent connectivity. However, layer 2/3 connections pool over other V1 neurons with different phases, leading to more complex cells. Spiking neurons are modeled as single-compartment exponential integrate-and-fire neurons simulated at 0.1 ms time steps with responses recorded at 1 ms temporal resolution. The simulation is not convolutional, and neurons were individually simulated across space: governed by the same connectivity principles but not with identical connectivity. As a result, how the spiking data from the simulation was generated is distinct from the deep neural network architecture that will be used to characterize its computations, which will be convolutional, composed of multiple layers of feedforward processing, and pool data over 16 ms time steps. Rather, the purpose of our DNN-based modeling approach is not to reproduce the biophysical mechanisms but rather capture the different visual computations represented in the simulation as a result.

**Figure 1:**
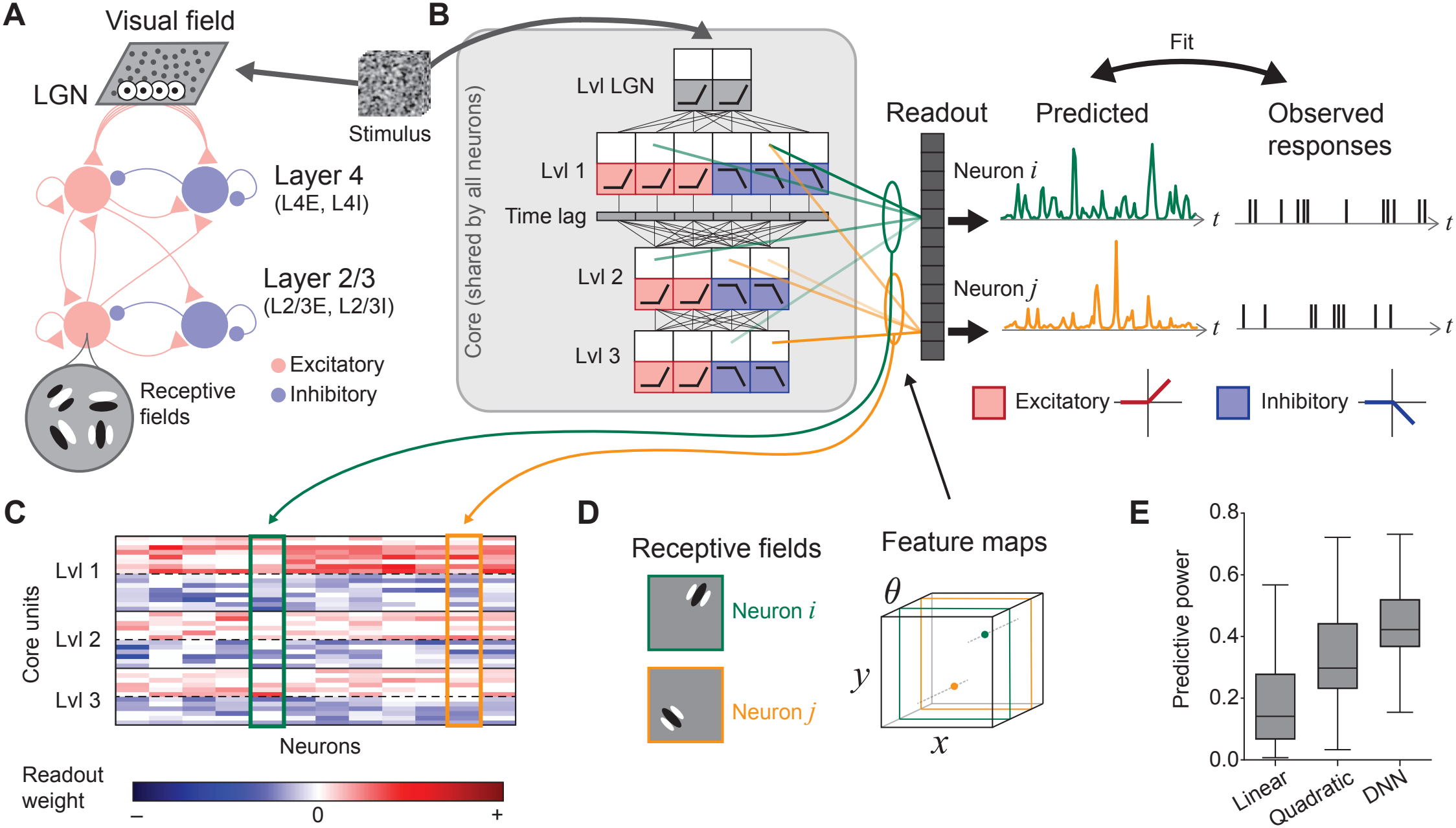
Predicting neuron responses with a deep neural network and extracting computational barcodes. (A) Wiring diagram of the simulated cat V1 circuit used to generate the data, showing visual field population, LGN input to layer 4, layer 4 to layer 2/3, excitatory and inhibitory connections, and V1 population receptive fields. (B) A deep neural network (DNN) is trained to predict each neuron’s observed response (generated from A) to the stimulus. The shared core consists of convolutional units arranged in levels (Lvl LGN, Lvl 1–3) with biological constraints: an LGN bottleneck, predetermined excitatory (red) and inhibitory (blue) units, and a time-lag stage. A readout takes input from the core and produces a predicted response for each modeled neuron, which is fit to the simulated responses. (C) Each neuron’s readout weights form its computational barcode. Barcodes are shown as a matrix of neurons (*x*-axis) by core units (*y*-axis), in order of the core hierarchy. (D) Spatial and orientation sampling in the readout, shown for two example neurons, *i* (green) and *j* (orange). Each neuron’s readout samples the core’s feature maps at an orientation (θ) and spatial position (*x, y*) taken from its linear receptive field. Because the barcode is separate from this sampling, neurons can be compared by computation regardless of their spatial or orientation tuning. (E) Predictive power across all neurons (n=1,491) for the DNN compared with linear and quadratic models.

The dataset we generated using the simulation was a virtual “receptive-field mapping” experiment, where responses were generated in response to a spatial “cloud” stimulus, consisting of 16 ms frames of spatiotemporal white noise that was spatially filtered to optimally drive V1 cells [37, 38] (see Methods). Out of the simulated population, we selected a sample of 1,491 V1 cells based on their receptive field position (see Methods), to perform our analysis on, meant to be analogous to the sampling of neural recordings in *in vivo* experiments. However, unlike in *in vivo* experiments (although see MICrONS, [39]), we knew the “ground truth” membership of the cells we sampled: excitatory (E) and inhibitory (I) cells in layer 4 and layer 2/3 (L4E, L4I, L2/3E, and L2/3I).

### Interpretable model architecture for extracting computational barcodes

To identify computational barcodes for the neurons in this simulated dataset, we first build a “foundation model” that predicts the responses of all “recorded” neurons. Following previous approaches [1–4, 25, 29, 40], this deep neural network (DNN) is composed of a shared “computational core” composed of several stacked LN levels, followed by a readout level that maps the shared parameters to each neuron in the recorded population (Fig. 1B). The readout level has one unit per recorded neuron and samples a single position from the convolutional output of the core based on that neuron’s receptive field location. Note that we refer to the layers of the core as “levels” so as not to be confused with cortical layers corresponding to our cell classes in the simulation. This core-readout structure has two benefits: (1) nearly all the parameters of the DNN are in the shared core and thus constrained by all the neural data [29]; and (2) the core establishes a common basis that all recorded neurons can be referenced to.

Unlike most other DNNs used to fit neural data, here our readout level receives inputs from <u>all</u> core units, (*i.e.*, from every relevant core level), so that the readout weights for each cell directly reflect the contributions of computations across core depth required to generate that cell’s response. Because the types of computations performed across different levels are hierarchically organized – with units in deeper levels generally mixing nonlinear spatial computations – a given neuron’s readout has access to both earlier- and later-stage computations. We define each neuron’s *computational barcode* as a vector of its readout weights (Fig. 1C; see Methods for details), that indicate which computations from the core are combined to best predict that neuron’s response. These barcodes thus live in an *N*-dimensional “barcode” space – where *N* is equal to the number of units in the core the readout pulls from – and whose geometry maps the range of computations present in the population and their relationships to each other.

The structure of the DNN has additional constraints that enhance the efficiency and interpretability of the resulting barcodes. First, we introduce an “LGN bottleneck” to bias the DNN bottleneck towards V1-like computations, by restricting the first level of the network to only two units: effectively forcing these units to capture the spatiotemporal processing that feeds into the rest of the DNN. We do not allow the readout level to connect to this “LGN level”. It only has access to all subsequent levels which we term: “V1 levels”. Second, we enforce all units in the V1 levels to be either excitatory (E; shown in red) or inhibitory (I; shown in blue), obeying Dale’s Principle [41]. We achieve this by multiplying a given unit’s output (after its ReLU nonlinearity) by +1 (excitatory) or -1 (inhibitory) and then constraining the next levels and readout level, that receive its input, to have positive weights. Half of each of the levels after the LGN level are made to be inhibitory. Finally, we introduce temporal lag layers between V1 levels, allowing for additional temporal combinations to occur in later levels.

We additionally make the core network to be convolutional, both in spatial position [1–4, 25, 29, 40] and orientation [42]. (The LGN level is the only level that is strictly spatially convolutional.) In other words, every computation performed in the core (i.e., every unit) has an output at every spatial position and across six orientations (0° to 150° in 30° increments), and each readout unit (corresponding to a given recorded neuron) only has access to core computations at a single spatial position and orientation corresponding to the spatial position and orientation of its receptive field (Fig. 1D) (see Methods). This convolutional structure instantiates the assumption that there is an equivalent set of “computations” in V1 for every orientation (cortical columns) and spatial position (cortical hypercolumns), such that barcodes will implicitly reflect computational differences not related to orientation preference and location in the visual field. On the practical side, it also means that the core network – and corresponding barcode space – need not allocate additional units and dimensions to represent the same computation at different spatial positions and orientations and allows for neural recordings taken at different spatial positions and orientations to constrain the same network parameters. How these biological and readout constraints influence the resulting barcodes will be explored in a later section.

We fit our DNN using standard methods of MAP estimation [29] and then measured the performance of our model by computing the predictive power of the generated model responses to test data (see methods). As expected from previous applications of DNNs to V1 data [1], our resulting DNN outperforms linear and quadratic (“energy”) models (i.e., GLMs and GQMs) fit to the same data (Fig. 1E), suggesting it captures a diversity of computation present across the V1 neural population.

### Is a distance metric appropriate for interpreting barcode space?

For the space spanned by the barcodes to be functionally meaningful, neurons with similar barcodes must presumably be performing similar computations, and – by extension – distances between the barcodes of two neurons should signal meaningful differences in their computations. This formulation suggests that computations might be organized by “distance” in barcode space, an idea we can test directly. Doing so requires a metric of barcode distance capable of distinguishing the significant types of computation across the recorded V1 population – in this case, the four distinct labels of neural computation corresponding to the four computational classes present in the V1 simulation.

We begin by defining a “vector distance” based on the correlation between the normalized barcodes of neurons *i* and *j*, **û***_i_* and **û***_j_* (i.e., the normalized dot product):

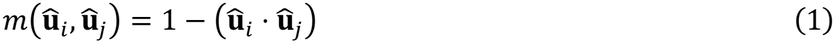

Normalization is necessary because the overall barcode magnitude scales with the firing rate (and nothing else), and we assume is not relevant to the computation. Because we constrain all units in the V1 levels to be either excitatory or inhibitory the dot product between two barcodes will always be positive (i.e. weights corresponding to excitatory units will always multiply together and the same for inhibitory units). We thus subtract this quantity from one to make the metric resemble distance with a value near 0 being close together and a value near 1 being farther apart.

Surprisingly, we found that the vector distance was only partially successful at distinguishing the four types of computations in our dataset (Fig. 2A & B). On the one hand, layer 2/3 cells are very close to each other relative to layer 4 cells. However, layer 4 cells do not follow this pattern and are more spread out from each other than to layer 2/3 cells.

**Figure 2:**
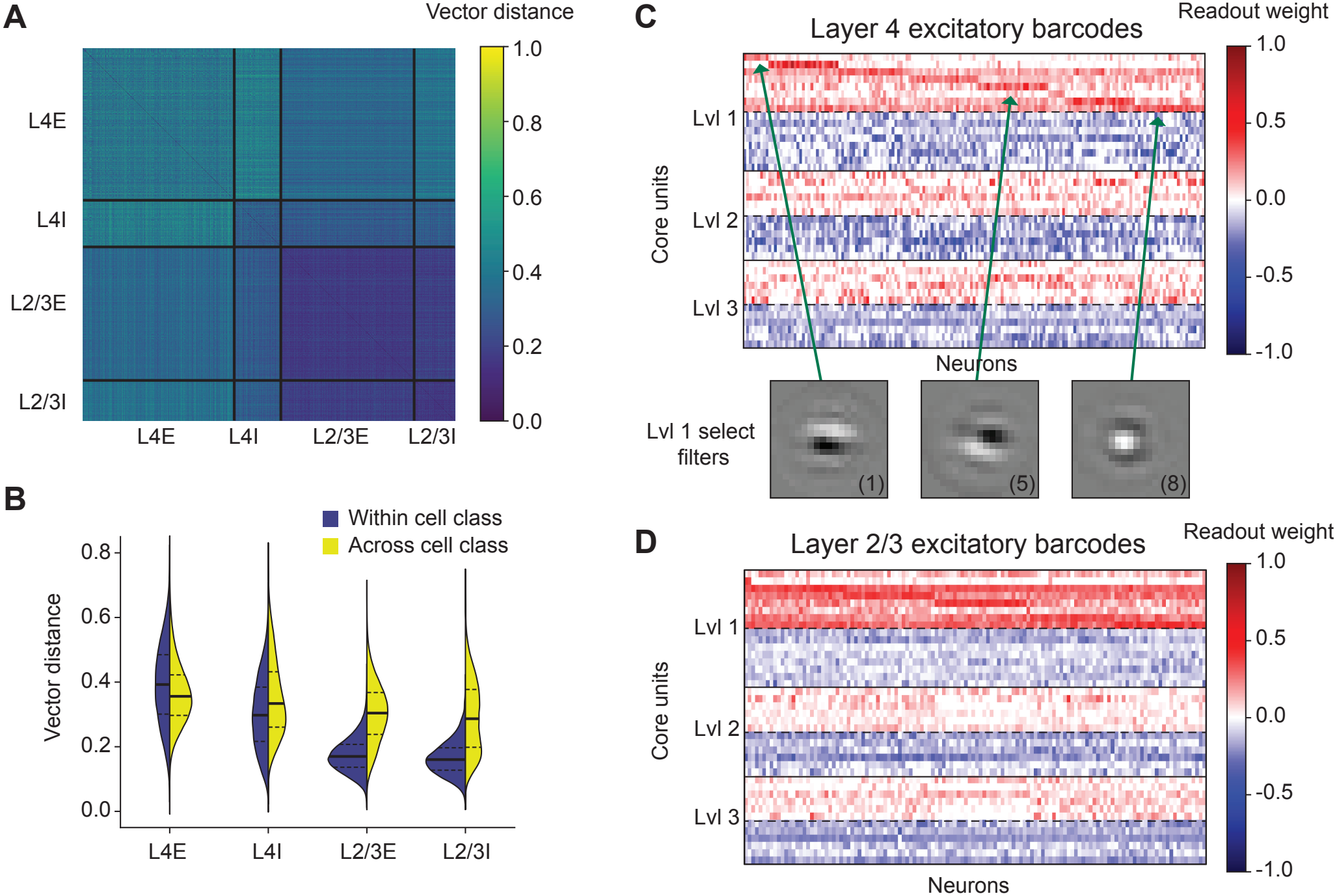
Vector distance between barcodes and cell class barcode evaluation. (A) Vector distance between barcodes organized by cell classes reveals close (in blue) Layer 2/3 cells and spread apart (in green) Layer 4 cells. (B) Violin plots of the distances within cell classes (in blue) and across cell classes (in yellow) show low internal distance and high external distance for Layer 2/3 cells, and the converse among Layer 4 cells. (C) Select Layer 4 excitatory barcodes sorted by the maximum positive weight in the first V1 level, showing a clear grouping of cells with the same preferred weights, leading to high internal distance. Select level 1 filters corresponding to Layer 4 groups are shown below. (D) Same plot as C for Layer 2/3 cells, showing less grouping among Layer 2/3 cells, which contributes to a low internal distance.

Why were layer 4 barcodes so far away from each other? We found that the barcodes of layer 4 neurons are generally dominated by a single or small set of excitatory weights on the first V1 level (Fig. 2C), but they differ in which unit they are most strongly connected to: making them about as different as possible. In contrast, the layer 2/3 cells share more filters and have more overlapping weights (Fig. 2D). These patterns in the barcodes are thus unsurprising when we consider the construction of layer 4 and 2/3 cells in the simulation (Fig. 1A): with layer 4 cells generally dominated by feedforward inputs from LGN leading to a preference for one or two linear filters. On the other hand, layer 2/3 cells are driven by a variety of layer 4 inputs and 2/3 recurrent connections, requiring input from a much wider range of units.

So, are large “vector distances” among layer 4 cells indicative of them performing different computations? (i.e., are different filters the same as different computations?) What if the filters themselves are quite similar? The naïve metric (vector distance) implicitly treated each unit in the DNN core as equally important in designating the computation. But what are considered similar and different computations ideally would depend on the overall range of computations across the population. Our observations above suggest that certain dimensions contribute to computational meaningful differences in the V1 population more than others. Additionally, computations described by sparse barcodes may also be a result of the particular instance of the DNN itself, since a larger DNN will potentially provide more ways to represent the same computations, resulting in neurons that have similar computations appearing to be more different from each other even when these filters are quite similar. One can design different metrics to address different assumptions about what constitutes a significant computation, but here we instead take an empirical approach to answer these questions in the next section.

### Meaningful directions reveal functional geometry of simulation population

Rather than looking at distance, which treats every dimension as equally important, it thus may be better to look at *directions* in barcode space, which can weight each dimension depending on how relevant it is to a particular distinction. Such directions would, in principle, maximize the distinction between computational classes in the population, allowing us to determine how well barcodes capture the range of computations present. Here, we ask whether there are meaningful directions in barcode space that recover the ground-truth labels in our simulated data.

Layer 4 and layer 2/3 neurons were separable along a single direction, **x**, identified by logistic regression (Fig. 3A) with a 98.0 ± 1.6% distinction accuracy (Fig. 3C). Consistent with observations made in Figure 2, excitatory units in the first level are a dominant contributor to the identification of this direction (Fig. 3B) further suggests that the computational difference between layer 4 and layer 2/3 is determined by sparse versus expansive computational preferences in level 1. We then used logistic regression to identify a direction **y** that distinguishes layer 4 excitatory from inhibitory neurons (Fig. 3D) and a direction **z** that distinguishes L2/3 excitatory from inhibitory neurons (Fig. 3E). Of which had a 99.1 ± 0.2% and 98.9 ± 0.3% classification accuracy for layer 4 and layer 2/3 respectively. Such accuracies were compared against chance performance due to the uneven ratio of excitatory to inhibitory cells (a 4:1 ratio of excitatory to inhibitory cells in both layers).

**Figure 3:**
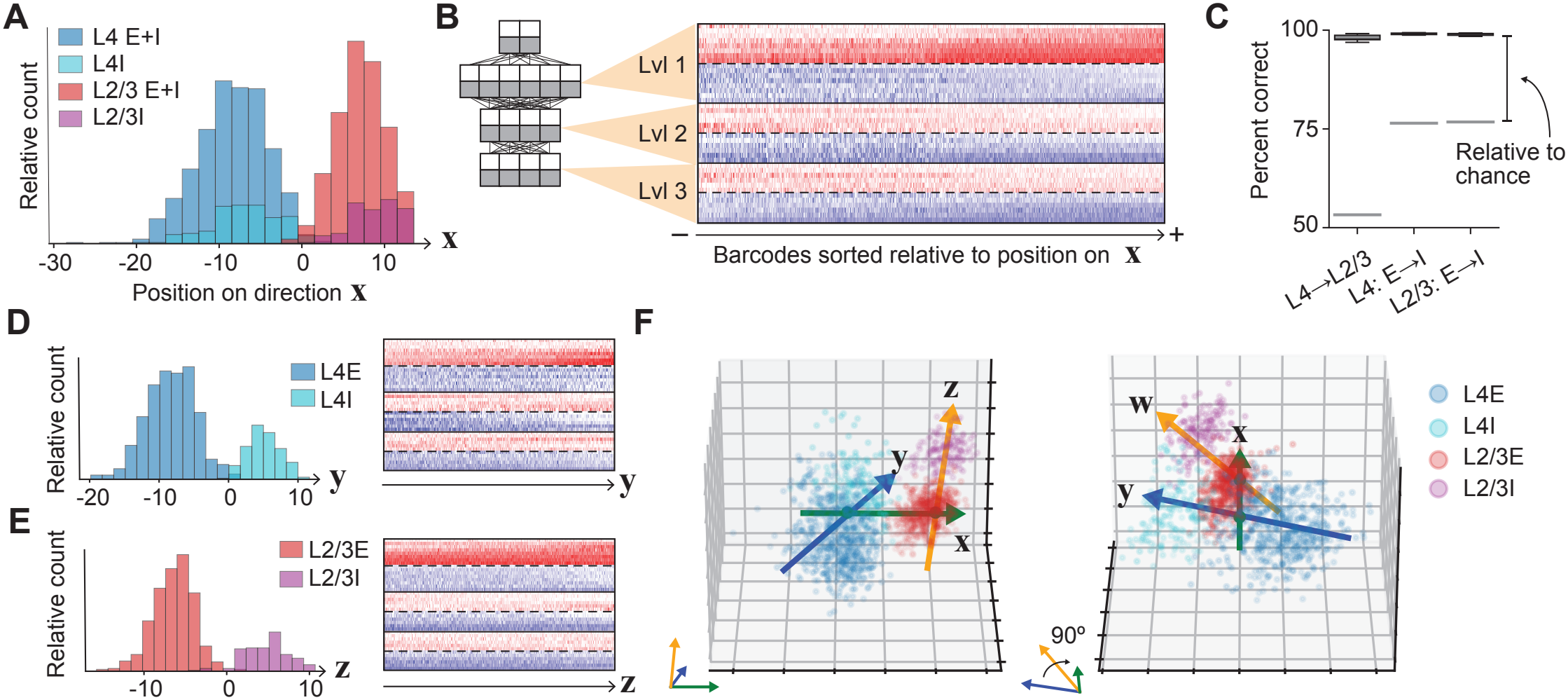
Supervised barcode analysis reveals geometric relationships between classes. (A) Histograms of neuron position along direction **x**, which separates L4 from L2/3 found using logistic regression. Counts are shown for L4 (E+I) and L2/3 (E+I), with the inhibitory subsets L4I and L2/3I overlaid. (B) Barcodes across three levels (Lvl 1–3) of the network hierarchy (schematic at left), sorted by position along **x**. (C) Classification accuracy (fraction correct) for three discriminations: L4 vs. L2/3, E vs. I within L4, and E vs. I within L2/3. Boxes show the distribution over n =10 seeds of the model. Gray lines mark chance for each task, which differs because of class balance. (D) *Left*: histogram of L4E and L4I neurons along **y** direction, which separates L4 E from I found using logistic regression. *Right*: barcodes sorted by position along **y**. (E) Same as in D, for L2/3 E versus I. (F) Two views, rotated 90° from one another, of the three-dimensional space spanned by **x** (green; L4 →L2/3), **y** (blue; L4: E→I) and **z** (orange; L2/3: E→I). Each point corresponds to one neuron’s barcode, colored by class (L4E, L4I, L2/3E, L2/3I). The small axes at lower left show the orientation of each view.

With these three meaningful directions in barcode space, we can visualize the computational *geometry* of all neurons in a 3-D orthonormalized version of the space with both barcodes and directions projected into the space (see Methods) (Fig. 3F). This space shows the computations represented by neurons within each of the four functional classes as largely separated clouds and visualizes the geometric relationship between their computations. Direction **x** separating layer 4 from layer 2/3 and direction **y** separating layer 4 excitatory from inhibitory neurons differ by approximately 66°, indicating that some of the computation distinguishing layer 4 from layer 2/3 also distinguishes layer 4 excitatory from inhibitory cells. In contrast, direction **z** lies nearly 84° from direction **x**, making it more geometrically distinct and suggesting that it relies on different computational markers within this population. And finally, direction **y** and direction **z**, the two excitatory/inhibitory directions, are approximately 52° apart indicating that there are some shared computational distinctions between excitatory and inhibitory cells in both layers. Together, these meaningful directions, both in the context of the DNN structure and in their geometric relation to each other, help reveal the computational landscape of the population and their functional relationships.

### Visualizing V1 computational space using dimensionality reduction of barcodes

For most (if not all) real datasets, computational classes are not known a priori and may or may not correspond to layer or genetically identified cell type [32, 33]. While any ascribed labels can be applied to identify their relationship across the whole population, such directions might not be those most significant to the population. For this, we must rely on an unsupervised approach, based on the ability to identify the dimensions of the barcodes most relevant to the computational distinctions within the neural population.

The default approach to finding significant dimensions in a high-dimensional space is to use principal components analysis (PCA), which can be directly applied to the barcodes to identify directions that explain the most “variance” across the data. However, we quickly see that the non-Gaussian distribution of computation in the dimensions can result in principal components that compress large numbers of neurons together (Fig. 4A), which results in the relevant directions being strongly weighted towards capturing outliers. Upon further review, the cells that fall within the high-density area correspond to layer 4 inhibitory and layer 2/3 cells (Fig. 4B), which as we saw above (Fig. 3) had similar computational distinctions from layer 4 excitatory cells, the outliers seen in the scatter plot.

**Figure 4.**
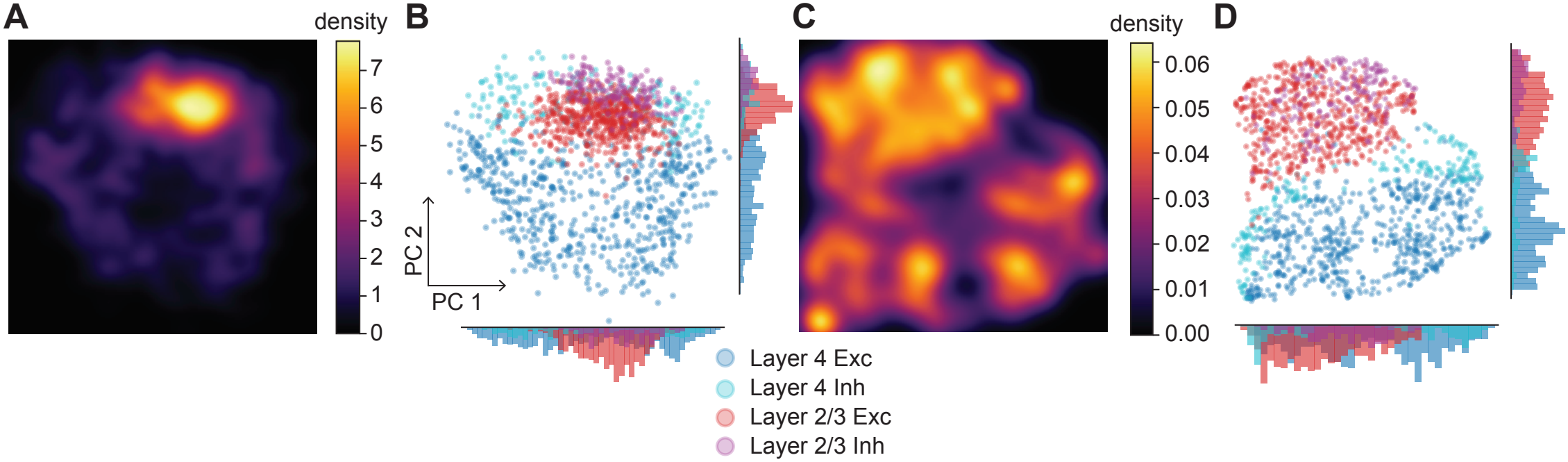
Linear versus nonlinear dimensionality reduction of barcodes. (A) Density heatmap of barcodes projected onto the first two principal components (PC 1 and PC 2). Density was estimated with a Gaussian kernel on a 200 × 200 grid. (B) Scatter plot of the same projection, with points colored by cell class. Marginal histograms of point density along PC 1 and PC 2 are shown at the bottom and right. (C, D) Same as in A and B, but using UMAP for dimensionality reduction. Because UMAP is nonlinear, its axes do not correspond to linear components as they do in PCA, so the axes in D are left unlabeled.

This limitation can be addressed with a nonlinear dimensionality reduction approach, such as Uniform Manifold Approximation and Projection (UMAP) [43], which prioritizes preserving pairwise distances within the population rather than its variance structure. The 2-D space identified by UMAP yields a much more uniform density (Fig. 4C) and, as a result, implicitly separates layer 4 from layer 2/3 neurons (Fig. 4D). In this space, layer 2/3 neurons are spread further apart from one another, even though their barcodes are more similar to each other than those of layer 4 neurons, so the pairwise computational distinctions among the population are better preserved.

Importantly, UMAP intrinsically warps the geometry of the population to spread it out more uniformly, and the resulting geometry can still largely be captured by subsequent linear projections in the full barcode space. Note that some re-mapping is necessary because the UMAP embedding is defined only for the data it was trained on and provides no algorithm for embedding new barcodes. We thus define “equivalent linear directions” in the full barcode space by the linear axis that best captures the geometric relations found by UMAP (see Methods). Projecting onto three dimensions lets us visualize the unsupervised computational relationships in the population (Fig. 5A) and compare them with the three-dimensional space found by supervised dimensionality reduction using cell labels (Fig. 3F). Unlike the supervised reduction in the previous section, this reduction uses no knowledge of the computational classes. The unsupervised 3-D space clearly contains the layer 4 versus layer 2/3 distinction, which we can again identify using logistic regression in the reduced space. In contrast, the directions that best separate excitatory from inhibitory (EI) cells are largely collapsed onto the same axis (Fig. 5A), making them harder to distinguish.

**Figure 5:**
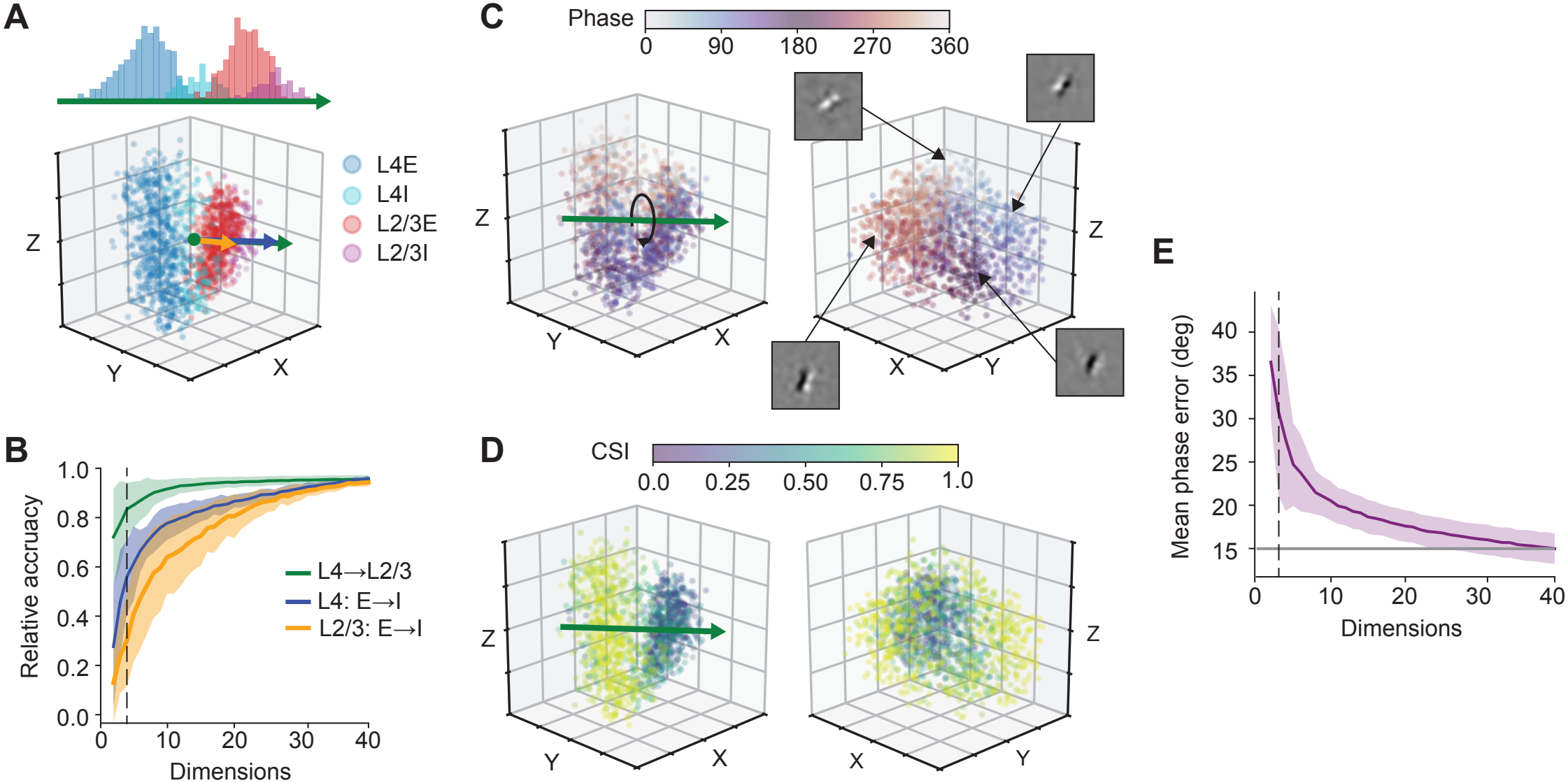
Unsupervised dimensionality reduction reveals the dominant computations in the population. (A) *Bottom*: Projection of barcodes onto an unsupervised 3-D linear basis, with points colored by cell class. The directions corresponding to the three cell-type distinctions are also plotted. *Top*: Histogram of all 3D points projected onto the dominant layer 4 → 2/3 direction (green), colored by cell class. (B) Mean relative accuracy (adjusted for chance - see methods) for each of the three cell class distinctions as a function of projection-space dimensionality. (C) *Left*: Same as A, with points colored by phase selectivity. The layer 4 → 2/3 direction (green) is shown along with an arrow (black) marking the direction of the phase distribution. *Right*: Same as left, rotated by 90°. Example receptive fields of varying phase are shown for the corresponding points in the 3D plot. (D) Same as C, with points colored by CSI. (E) Mean phase error (degrees) as a function of projection-space dimensionality. The gray horizontal line marks the mean phase error using the full barcode space (≈15°). In B and E, shaded regions show the standard deviation across 10 model initializations, and the dashed line marks three dimensions, the setting used in A, C, & D.

We can quantify how much of each computational distinction in the full barcode space is retained in the unsupervised *d*-dimensional space by comparing classification accuracy relative to chance (see Methods; Fig. 5B). This shows how much each class distinction contributes to computation across the whole population. The L4 versus L2/3 distinction is among the most important, remaining largely present even in low-dimensional spaces. By contrast, the L4 EI distinction requires about 10 dimensions to match the accuracy that L4 versus L2/3 reaches with 2 dimensions, and the L2/3 EI distinction requires nearly 20. Although all these distinctions can be found in the full barcode space, the unsupervised analysis thus reveals how prominent each one is in the population’s computations.

What other computations in the population are more prominent than the distinctions between computational classes? By comparing linear and quadratic models in different parts of the 3-D unsupervised space, we found that the remaining axes correlate with each cell’s phase selectivity (Fig. 5C; see Methods for how phase is computed). Although we did not initially consider this feature relevant to computation, like orientation, phase is of course fundamental to how specific receptive field are built through the connectivity from the LGN to layer 4 E and I cells in the simulation (Fig. 1A). However, unlike orientation and visual field location, phase has no corresponding convolutional dimension in the DNN. (Conversely, we will show in the following section that DNN’s with lack of orientation equivariance causes orientation to dominate the computational distinctions.) The geometry of the space reflects this: phase is arranged circularly in a plane perpendicular to the cell-type direction. Phase selectivity spreads layer 4 cells out to a larger radius, whereas layer 2/3 cells remain concentrated near the center of the two phase-related dimensions. Single phase selectivity is naturally not defined for complex cells, which classically, and in the simulation, pool across phase. To quantify this, we measured a complex-to-simple index (CSI; see Methods), which ranges from 0 (fully quadratic, i.e., a complex cell) to 1 (fully linear, i.e., a simple cell). In the simulation, layer 4 cells are dominated by LGN input and therefore lie at the simple end of the spectrum (CSI near 1), whereas layer 2/3 cells typically receive input from layer 4 cells of different phases and therefore tend toward 0. As a result, the 3-D space places complex cells near the center of the phase plane and simple cells farther out, producing a bull’s-eye geometry (Fig. 5D). Unsurprisingly, the CSI axis is very similar to the L4 versus L2/3 distinction.

Although phase largely explains the additional dimensions of the 3-D space, the correspondence improves in higher dimensions, such that phase is decodable to within 15 degrees in the full barcode space (Fig. 5E). Nevertheless, phase can be decoded with less than 20 degrees of error within just 10 dimensions. This illustrates how computations, that cell-type distinctions do not anticipate such as phase, might dominate V1 computation in real datasets (whether or not they are interesting to us), and how unsupervised dimensionality reduction can reveal them and thus account for them in considering the computational relationships of neurons across the population.

### The effect of biological based model architecture on barcode space geometry

Thus, the geometry of barcode space depends on how barcodes are generated, the assumptions built into our DNN architecture can contribute to the structure we observe, and its interpretability. In particular, our DNN combined biologically motivated assumptions about its structure (Fig. 1B) with an additional convolutional dimension (Fig. 1D) to capture equivariance to orientation [42].

To begin with, the “LGN bottleneck” in the DNN core resulted in the bulk of spatiotemporal processing in the first level. This led to spatiotemporal profiles of the “LGN-level” units in our trained DNN to closely match those of the simulated units known to have generated the data (Fig. 6A). The model inferred these computations from V1 data alone: it was not trained on LGN data, and the only constraint on the LGN level was the bottleneck itself. This resemblance to the generative computations also makes subsequent processing more interpretable. Filter weights in the first V1 level, which integrates widely over space (i.e., has a larger convolutional width), could then be interpreted as integrating ON and OFF inputs across space. Many of these units developed Gabor-like receptive fields with a “push–pull” structure (Fig. 6B), level, does not constrain units to be exclusively excitatory or inhibitory, performs all temporal processing in the first level (with no additional temporal lags deeper in the architecture), and uses a readout that integrates input from only the last core level rather than all core levels. Although the vanilla model has approximately 22% better predictive performance than our interpretable model (Fig. 6C), the interpretable model distinguishes the four cell classes more clearly in lower dimensions than the vanilla model (Fig. 6D and E). Because the vanilla model does not account for orientation invariance, orientation becomes a dominant feature of its 3-D barcode space, unlike that of the interpretable model (Fig. 6D). Thus, without the constraints of the interpretable model, computational differences that we know exist in our simulation are obscured by orientation and are harder to identify.

**Figure 6:**
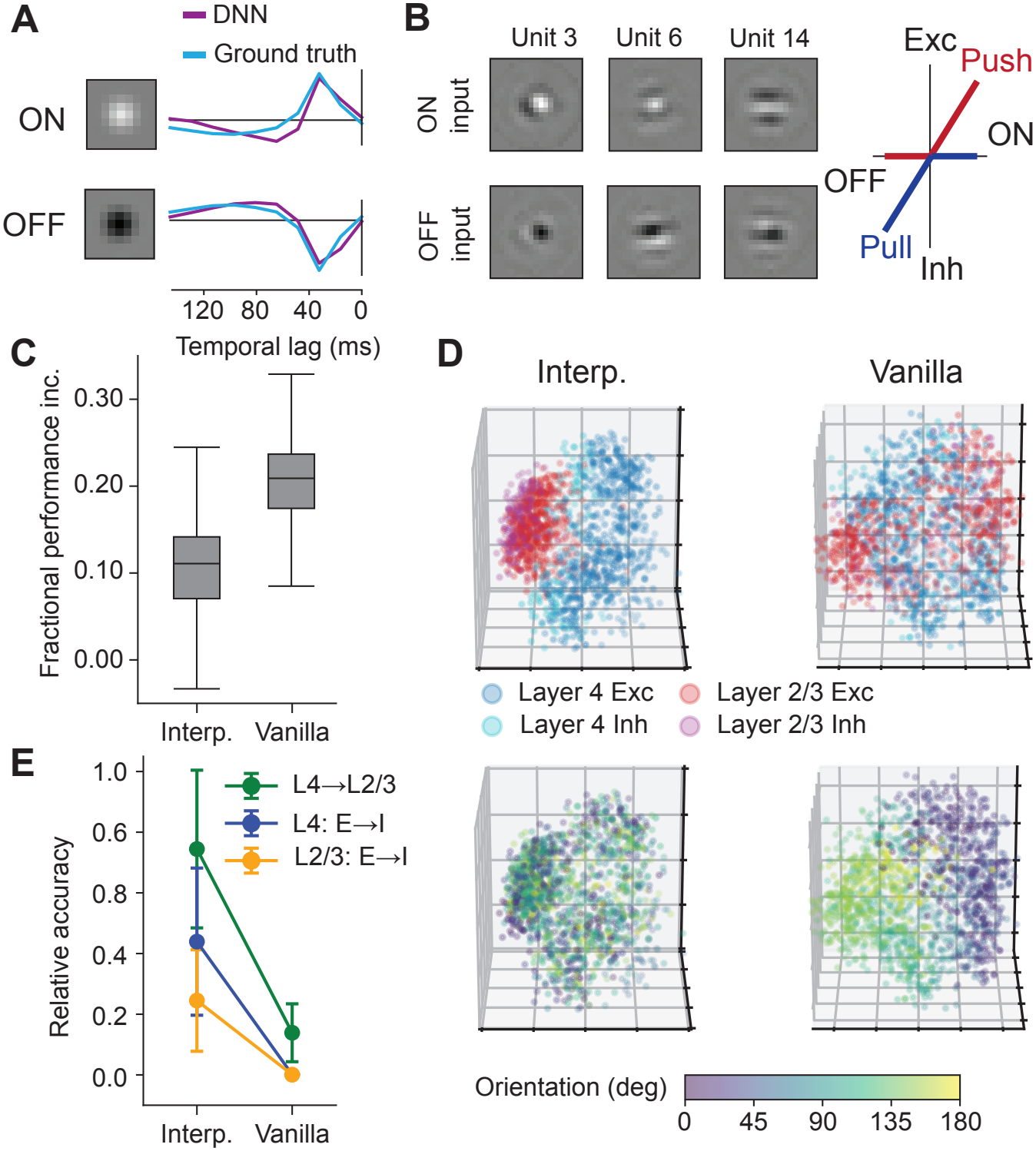
Model architecture affects computations captured in 3D space. (A) LGN level filters and temporal kernels predicted by the model (purple) and the simulation ground truth (blue). (B) Example filters in the first V1 level, from both ON (top row) and OFF (bottom row) LGN units, showcasing push-pull computation. (C) Performance of the best cross validated (across 10 seeds) interpretable model (Interp.) and vanilla model as measured by the difference between the deep model and the baseline quadratic model’s predictive power. (D) Linear 3-D projection space of the interpretable model (left) and vanilla model (right). Points are colored by class label (top) and orientation preference (bottom). (E) Mean relative accuracy for each of the three cell class distinctions. Error bars indicate +/- std across 10 seed of each model type.

### Models trained on macaque V1 data reveal a robust computational space

While neurons recorded in experiments (rather than those in simulation) are generally not conveniently labeled like our simulation data, we can still apply our supervised and unsupervised approaches to them and consider a previously published data of macaque V1 neurons responding to grayscale natural images [27]. Notably, because the computational classes of the neurons recorded in this experiment are not known – and in fact it is not known if there are distinct classes [44] – we cannot compare against ground truth computation distinctions. Instead, here we demonstrate that our unsupervised method reveals a robust (reproducible) computational structure in the V1 population, and supervision can identify the importance of and directions of known classifications in the dataset.

The data used to train our model contains spike trains of two awake, fixating rhesus macaques using a 32-channel cross-laminar linear array. During each trial, a set of images were sampled uniformly from the ImageNet Large-Scale Visual Recognition Challenge (ILSVRC-2012) dataset [45] and were presented consecutively for 120 ms each. Spikes were counted in the window 40-160 ms. Following previous analyses on this dataset [27], we ignore the temporal response of each cell and instead use the total number of spikes, over the 120ms window, as our target response, as was done in the original study. Out of the original 458 V1 neurons, 369 were used for modeling due to a fraction of explainable variance greater than 0.15 (see Methods).

Although we cannot know whether the resulting models identify the correct computational distinctions, we can evaluate whether they identify consistent ones. We therefore fit 12 models initialized with different random seeds and asked whether they produced consistent computational geometries. All models performed above baseline (Fig. 7A), and a comparison of the pairwise distances between all points in each space (see Methods) showed that our unsupervised approach recovered a consistent 3-D space (Fig. 8B). The computational distinctions captured by this space are therefore reproducible and meaningful for describing the population.

**Figure 7:**
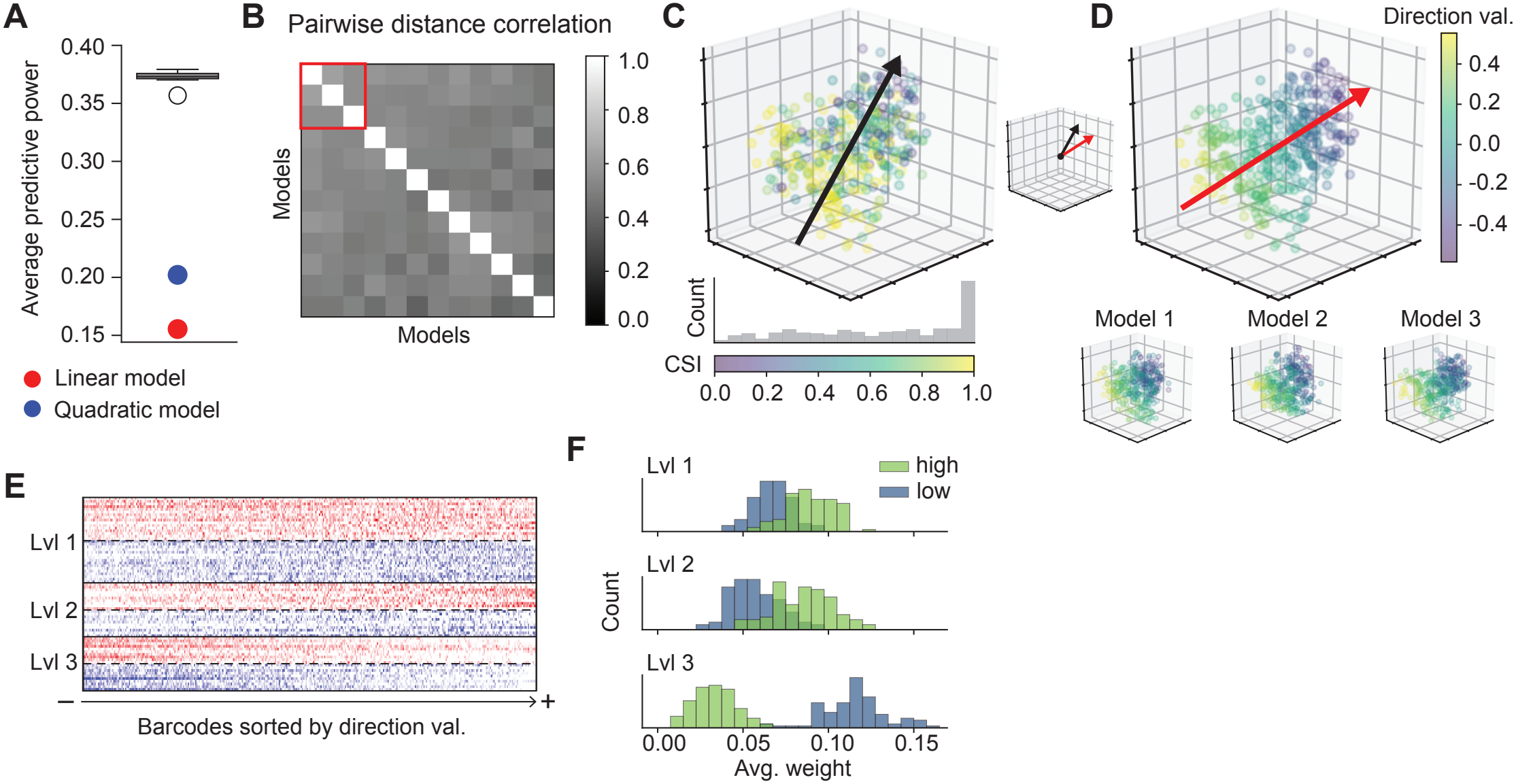
The macaque V1 projection space displays a robust hierarchical computational structure. (A) Average predictive power of 12 models, each initialized with a different seed, compared to the linear (red) and quadratic (blue) models. (B) Pairwise distance correlation matrix of the 3-D projection spaces of the 12 models, sorted from most correlated (top) to least correlated (bottom). (C) 3-D barcode projection of the model with the highest cross-validated performance. Points are colored by CSI value, with the CSI distribution shown below. (D) *Top*: Same projection space as in C, colored by direction value (red). *Bottom*: The three models highlighted in B, colored by the same direction value as above to show consistency across models. (E) Barcodes used to derive the 3-D space in C and D, ordered by their corresponding direction values. (F) Histogram of the average barcode weights for each of the three DNN levels, compared between the 100 points with the lowest direction values (low) and the 100 points with the highest (high).

As in the simulated data, CSI is a noticeable structure in this space (Fig. 7C), with an identifiable direction (black) recovered by linear regression (mean linear regression error: 0.21 ± 0.15). Unlike the space learned from the simulated data, however, this space contains no distinct clusters of cells. Instead, the cells are distributed along a continuum that is only partly associated with CSI. We identified this dominant direction (red) (Fig. 7D) and found that it is strongly influenced by hierarchical preferences among the barcodes (see Methods). Lower values correspond to cells preferring units in the last level, whereas higher values correspond to cells preferring units in the first and second levels (Fig. 7E&F). The geometric relationship between this hierarchy direction and the CSI direction reflects the computational nature of simple and complex cells, with simple cells relying on earlier computations in the hierarchy and complex cells on deeper ones. Our approach thus robustly reveals richer computational distinctions within the V1 population than the simple/complex dichotomy alone, with consistent geometries across model initializations.

## DISCUSSION

Here, we evaluated a new means of understanding single neural function in the context of populations using computational barcodes. To do so, we fit models to simulated primary visual cortex (V1) data with ground-truth computational labels, which let us validate whether barcodes capture cell-group distinctions within a shared computational basis. Supervised methods revealed the computations underlying labeled aspects of the cells, which could be related back to how they were constructed in producing the simulation. Unsupervised methods highlighted the major computational axes across the population, which were (but may not be) influenced by the computational class type (and their position in the circuit). We also showed that this interpretability is enhanced by using a DNN that included biologically inspired structure as well as spatially and orientation-invariant readout. These findings demonstrate that computational barcodes can identify meaningful functional distinctions among V1 populations and describe the resulting geometric relationships of their function in the context of population-level computation.

### Previous applications of computational barcodes

The computational barcoding approach has previously been used to analyze V1 data in several experimental datasets [30–33], usually with the goal of identifying functionally distinct clusters within V1 populations. However, most struggled to establish the presence of such clusters because the grouping was indistinct or inconsistent, in contrast to applications to neuron populations in the retina (Nellen 2025). However, it is not known whether this is a failure of the computational barcoding approach, or simply that V1 neurons perform computations along a continuum – even within genetically or anatomically identified cell types. We address this issue by using simulated data with ground-truth knowledge of functionally distinct computational classes. Knowing the computational classes allowed our supervised methods to distinguish them (above 90% accuracy for all group distinctions), which was consistent with the success of such methods in models trained on real data [4]. Our unsupervised methods, however, revealed that not all computational distinctions had equivalent importance when considering the computations supported by the population. For example, excitatory and inhibitory subgroups were largely indistinguishable in 3-D representations and required dimensions well above three to separate. Instead, the axes and pairwise relations found using unsupervised techniques reflected functional properties unrelated to cell group, such as phase (for our interpretable model) and orientation (for our vanilla model). It is therefore understandable why distinct V1 clusters were difficult to identify in previous studies: they may have been overshadowed by other sources of variation that may be important for what V1 computes, but not the labels that were being tested. This does not diminish the value of barcodes as computational markers. Rather, they may be better suited to other classification purposes and to identifying the functional geometry within a population (see further discussion of this point below).

### Alternative approaches to characterizing neural function

Most previous methods for characterizing neuron function are based on feature selectivity, following the notion that a sensory neuron’s function is to signal the presence of a stimulus feature. This derives from most characterizations of visual neurons based on simple stimuli (like gratings) or simple models (like the LN model), which explicitly view visual neurons as feature detectors. This intuition has now been extended to nonlinear characterizations such as those based on DNNs [14, 19, 20] and still represent the most prominent way of characterizing neural function. In these cases, a “most exciting image” (MEI) is based on identifying the single stimulus that maximally drives a modeled neuron. Furthermore, just as complex cells in V1 might be selective to multiple features, such approaches can be generalized to identify multiple “features” driving neurons, either explicitly focused on identifying invariant manifolds [18] or a catalog of features that drive the neuron across time [17, 26]. However, while this satisfies our dominant intuition to know what stimuli “drive” neurons, it is limited to describing neurons that only respond to a small number of features, and/or have clearly identifiable invariances. Computation, by contrast, is not tied to a particular representational space; it instead identifies the processes that result in neuronal activity, including its feature selectivity. The only constraint on barcodes is the shared computational basis determined by the DNN and the data it was fit to. Furthermore, while feature selectivity can be harder to capture (or even define) in mid-level and in many cases higher-order visual areas, barcodes can in principle be used in any area that can be predicted using DNNs [5, 20, 27, 28, 46, 47] and potentially distinguish between neurons across visual hierarchies as well. Thus, computational barcodes thus allow a more inclusive definition of neural function, while offering a more generalizable means to consider population function.

### Identifying cell types versus a continuum

A long-standing aim has been to attach physiological markers to specific cell types. Although this has been successful for retinal ganglion cells [48], there is yet no clear indication that the same can be done in V1 and higher-order areas [32, 48]. As described above, attempts to find clear clusters of neurons based on their computational barcodes rarely led to consistent groups. While our unsupervised 3-D space, derived from models trained on the simulated data, did reveal relatively distinct clusters of layer 4 and 2/3 neurons, the barcode space derived from macaque V1 data also did not show distinct clusters, and instead only a continuous distribution of neurons linked to computational hierarchy (also see Dyballa2025). These differing results may reflect the nature of the data: the simulation is highly discrete and contained within a simple circuit, so it may not be indicative of the more complex circuits of the true visual cortex. Furthermore, while there does appear to be a large number of discrete cell types in the cortex rather than a continuous gradient of morphologic and/or transcriptomic states (Mouse: [49, 50] Macaque: [51]), it is not necessarily the case that a given cell type is limited to perform one type of computation or whether different cell types always perform different computations. For example, a given inhibitory subtype like a basket cell might have computations that depend on what its excitatory inputs are, which could differ across layers or even laterally in different cortical columns. We argue that to understand the computational roles of cell types – and even whether they are associated with discrete computational classes – requires a general method to characterize population-level computations, and computational barcodes are meant to fill that role, to be used in tandem with the increasingly exciting array of experimental data that combined computational characterizations with labeled cell types (e.g., MICrONS data [39]).

In summary, computational barcodes reliably captured ground-truth functional distinctions in simulated V1 data, though the dominant axes of variation did not always align with the defined computational classes in the simulation. This helps explain why previous attempts to find distinct V1 clusters were inconclusive, and it clarifies that barcodes are well suited to revealing the functional geometry of a population. Because barcodes are not tied to a specific feature space, computational barcodes can complement feature-based methods and can be extend to higher-order areas. Applying them to large-scale recordings with labeled cell types will be the key next step in linking neuron function to population sensory processing.

## MATERIALS & METHODS

### Cat V1 data simulation

For the bulk of the results in this paper, we applied our computational barcode approach to a dataset generated using a large-scale spiking model of cat primary visual cortex (V1) developed by Antolík et al. (2024). This is a simulation of cortical layers 4 and 2/3 over a 5.0×5.0 mm patch centered at about 3° eccentricity, corresponding to roughly 5°×5° of visual field. It contains 108,150 neurons and 155 million synapses, which is roughly 10% of the neuron density of the cat visual cortex [52]. Neurons are split equally between the two layers [52], and each layer has excitatory and inhibitory populations in a 4:1 ratio [53, 54].

All neurons are single-compartment exponential integrate-and-fire units with conductance-based synapses. First, LGN neurons are simulated as a retino-thalamic model of ON and OFF center-surround LGN neurons. These neurons have difference-of-Gaussians spatial profile and a biphasic temporal profile defined by a difference of gamma functions [55]. Then, layer 4 neurons receive thalamic afferents that are determined for each neuron by sampling from a Gabor-shaped probability profile overlaid on the ON and OFF LGN inputs. Each layer-4 neuron’s preferred orientation and phase preference is thus set by this Gabor, where orientation relates to the orientation map imposed and phase is assigned randomly. Layer 4 intra-laminar connectivity has a push-pull organization [56] with opposing connectivity from excitatory (“push”) and inhibitory (“pull”) inputs. Within layer 4 and 2/3 cells, cortico-cortical connectivity falls off with distance according to profiles fitted to published reconstructions [57–59]. Next, about 22% of layer 2/3 inputs come from layer 4 excitatory neurons through a narrow, distance-dependent projection, and the remainder from recurrent layer 2/3 connections, which combine a short-range component with a long-range component biased toward similar orientation preference. Layer 4 to layer 2/3 connections are not specific to receptive-field phase, which yields predominantly complex-like responses in layer 2/3. Because layers 5 and 6 are not modeled, the indirect feedback loop from layer 2/3 back to layer 4 [60] was replaced by a direct layer 2/3 to layer 4 pathways with the same connection geometry as the feedforward projection, comprising 20% of the inputs to layer 4.

Each layer contained excitatory and inhibitory, with inhibitory neurons having a higher membrane resistance (300 vs. 250 MΩ) [61] and a shorter refractory period (0.5 vs. 2 ms). Inhibitory neurons projected only within their own layer, whereas excitatory neurons also projected between layers. Overall, the parameter differences between the two cell types capture the higher excitability and maximum sustained firing rates of inhibitory neurons seen experimentally [62].

An independent white-noise current injected into each LGN neuron is the only source of noise in the model, which produces spontaneous LGN firing of about 17 spikes/s (ON) and 8 spikes/s (OFF) [63]. Differences in responses of every neuron also relates to its distinct connection profiles, which (as described above) are stochastically sampled. With the simulation specified as such, it is able to reproduce a range of V1 properties including stimulus-locked subthreshold variability, contrast-invariant orientation tuning, size tuning, stimulus-dependent firing precision, and simple and complex cell classes. For more information about the simulation please see [35].

The dataset used in our study was generated using the simulation to perform a “receptive-field mapping” experiment, where responses were generated in response to a spatial “cloud” stimulus (see below) at 60 Hz, with 3.55 hours of neural responses generated including 10 repeats of an 8-minute unique cloud stimulus set used to evaluate model performance. Out of the 108,150 total neurons 1,491 were sampled from the center of the simulation (within 0.3°) to allow us to consider a smaller stimulus and population. This sampling led to 607 layer 4 excitatory, 187 layer 4 inhibitory, 535 layer-2/3 excitatory, and 162 layer-2/3 inhibitory cells.

### Grayscale cloud stimulus for simulation data

We presented gray-scale cloud stimuli [37, 38], to the simulation for our receptive field experiment, a type of noise stimulus that is designed to optimally drive V1 response without biasing towards specific features and avoiding the complexity of natural scenes. Each stimulus frame was generated using spatially band-passed noise, designed to include a higher fraction of spatial frequencies that optimally drive V1 neurons. In this case, we combined cloud stimuli with three different spatial scales spanning the range of V1 selectivity in the simulation. The resulting simulated experiment consisted of 480,000 frames at 60 Hz resolution (133 minutes), which was split into training and validation sets using 5-fold validation. The dataset also included an additional 30,000 frames (not part of the train/validation set) that were repeated 10 times for model performance testing. The simulation was presented with stimulus of size 220x220 pixels over 11 squared degrees of visual field but was cropped and down sampled by a factor of 3 for efficient model training to 40x40 by averaging over every 3 pixels.

### Macaque V1 recordings

We also applied our computational barcode approach to a publicly available dataset with recordings of V1 neurons in the macaque [27]. These recordings were made using a 32-channel linear silicon probe from neurons at eccentricities 2–3° during presentation of flashed natural images. The natural images (grayscale ImageNet [45]) were shown for 120 ms each, in sequences of 15 without blank intervals, while the animal maintained fixation. About 24,000 unique images were shown once each, and a fixed set of 75 test images was repeated 40–50 times. The response to each image was a single spike count for each neuron over the 40–160 ms time window following each image onset. Neurons with a fraction of explainable variance below 0.15 on the repeated test images were excluded, which left 369 neurons out of the original 458. We used 5-fold cross-validation on the unique images to fit the model, and report performance using explainable variance [27, 64] on the 75 test images.

### Generalized linear and quadratic models

To calculate receptive field properties of each neuron and gauge baseline levels of model performance, we fit generalized linear models (GLMs) [65] and generalized quadratic models (GQMs) [66, 67]. For a given neuron *n*’s predicted response 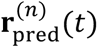, to a stimulus **s**(*t*), presented at time *t*, the GLM prediction is given by,

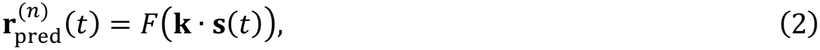

where **k** is the linear filter with the same height and width dimensions as the stimulus and *F*(·) is the nonlinear softplus function. The GQM prediction is given by,

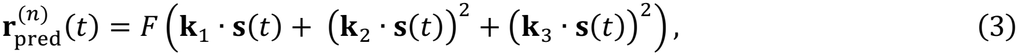

where **k**_1_ is the filter for the linear term of the model and **k**_2_ and **k**_3_ are the filters of the two quadratic terms. These filters were spatiotemporal of dimensions 60×60×11 (11 time lags) to fit the simulation data and spatial only of dimensions 50×50 to fit the macaque data.

#### Receptive field location

To locate the receptive field position of a given cell we use the filters from its GQM model. For neurons from the simulated data, the receptive field center location, for neuron *n*, as a point on the *x*, *y* plane in stimulus dimensions is computed as follow,

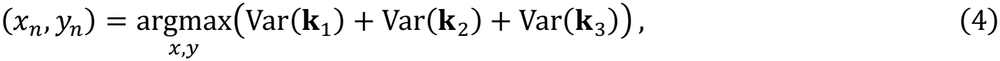

where **k**_1_, **k**_2_, and **k**_3_ are the linear a quadratic filter of the GQM model (Eq. 3), and Var(**k***_i_*) is the variance of that filter over lags. Since there are no time lags in the macaque V1 data, the receptive field center location, for neuron *n* is instead computed as,

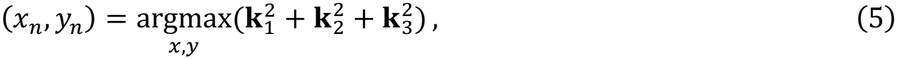

All filters are squared to ensure all summed values are positive. The position is thus the position of maximum power across all three filters.

#### Orientation

To determine the orientation selectivity of each neuron, we sum the spatial frequency power across all three filters from a given neuron’s GQM. For each filter element *k_i_*(*t*, *x*, *y*), we computed the 2-D spatial frequency power spectrum *P*(*f_x_*, *f_y_*), and rotated it in increments of 6° from 0–180° using bilinear interpolation. For each rotated spectrum by angle *θ*, we computed the ratio of the peak column sum to the peak row sum,

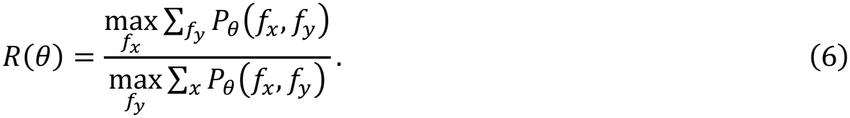

The preferred orientation *θ*^∗^ was obtained from the rotation that maximized this ratio,

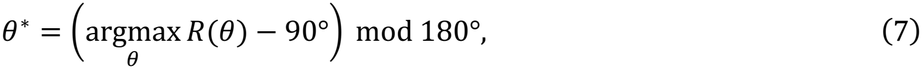

with *θ*^∗^ = 0 corresponding to vertical orientation.

#### Phase

For the simulated data, we also measured each neuron’s phase selectivity by fitting a 2-D Gabor to its linear filter (from its GQM) at the peak temporal lag.

#### Distinguishing simple and complex cells

For both simulated and macaque data, we quantify how simple or complex each neuron is by using its GQM to compute its complex-to-simple index (CSI). The CSI is computed by measuring the total variance from the GQM models linear term output, Var_lin_, compared to the total variance from the two quadratic term outputs summed together, Var_quad_,

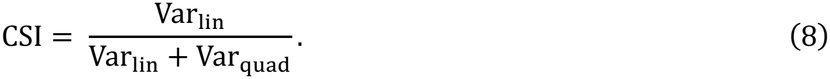

Values range from 0 to 1 with 1 being highly linear (i.e. a simple cell) and 0 being highly quadratic (i.e. a complex cell).

### Deep neural network models

#### Interpretable model architecture for simulated V1 data

We modeled neuronal responses with a deep neural network (DNN) consisting of a shared “core” and a neuron-specific readout. The core comprises four convolutional levels: a spatiotemporal LGN bottleneck followed by three orientation-convolutional V1 levels. A fixed time-lag operation separates the first V1 level from the other two. All convolutional levels in the core use rectified linear (ReLU) activations. Inputs are zero-padded so that every level preserves the 40×40 spatial dimensions of the stimulus.

The first core level, which we name the LGN level, contains two convolutional units, each with a spatiotemporal filter of size 9×9×10 (height × width × time lags). The LGN level in the followed by the first V1 level contains 16 units with 19×19 spatial filters applied to the two LGN outputs. Each filter is rotated at six orientations, and each rotated copy is convolved with the input. The output of this level is then delayed by one time step. This operation has no learnable parameters and allows the subsequent levels to capture the delayed responses of cells performing computations later in the visual hierarchy. The delayed signal passes through two further orientation-convolutional V1 levels, each with 12 units and 1×1 filters. We chose a filter width of 1 to avoid distortion when rotating filters. Each orientation is processed separately with the same weights. Each unit in the V1 levels is constrained to be either excitatory or inhibitory, obeying Dale’s principle. After the ReLU nonlinearity, a unit’s output is multiplied by +1 (excitatory) or −1 (inhibitory). All weights in subsequent levels and in the readout that receive these outputs are constrained to be non-negative. Half of the units in each V1 level are inhibitory (8 of 16 in the first level and 6 of 12 in each of the other two). The LGN level is not subject to this constraint.

The readout contains one unit per recorded neuron and draws on the outputs of all three V1 levels. The predicted response 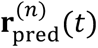 (*t*) of neuron *n* at time *t* is,

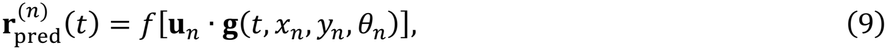

where *f*(·) is a softplus function, **u***_n_* is the neuron specific readout weights, and **g**(*t*) is the set of feature maps from the core at time point *t* and is sampled at the given neurons receptive field position (*x_n_*, *y_n_*) and orientation *θ_n_*. Concatenating the three V1 levels gives 40 features per neuron (16+12+12).

#### Vanilla model

To compare our model with a more traditional DNN architecture we construct a vanilla model that has 3 levels, with 32 spatial convolutional units in each level, and ReLU nonlinearities. The first level contains temporal processing across 11 time lags and filter widths of 19×19, with the last two levels containing no temporal processing and filter widths of 9×9. There are no excitatory/inhibitory constrains on any level in the vanilla model. Unlike the interpretable model, the readout of the vanilla model takes input from the last level only and since the core does not contain orientation convolution, there is no orientation sampling, only spatial.

#### Interpretable model architecture used for macaque V1 data

For models trained on the macaque V1 data, we followed the architecture designed for the simulated data as closely as possible. The macaque model retains the LGN bottleneck level, with two 9×9 filters, and the constraint that V1 units be either excitatory or inhibitory, in a 1:1 ratio at each level. Unlike the simulation model, it performs no temporal processing, because the data were preprocessed to remove temporal response dynamics (responses were summed over a 120 ms window). The LGN filters are therefore purely spatial, and there are no time-lag layers between V1 levels. To achieve satisfactory predictive performance, we increased the size of the model. The first V1 level contains 32 units (16 excitatory, 16 inhibitory) with 25×25 filters, and each of the last two V1 levels contains 20 units (10 excitatory, 10 inhibitory) with 1×1 filters. All other aspects of the model, including the scaffold architecture and the spatial and orientation convolutions, are the same as in the simulation model.

#### Model training

All models trained on simulated data (including the GLM and GQM models) were trained to minimize a per-spike negative Poisson log-likelihood (LL):

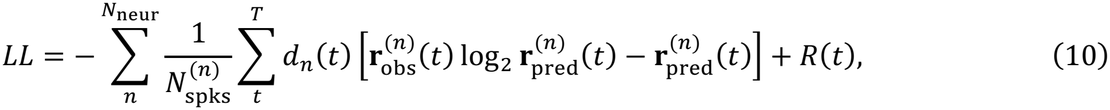

where *N*_neur_ is the number of neurons, 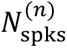 is the total number of spikes in time span (0, *T*) for neuron *n*, *d_n_*(*t*) = 1 for all time points where there is recorded data for neuron *n*, 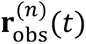 is the observed response of neuron *n* at time point *t*, and *R*(*t*) is the encompassing regularization penalty term.

GLM and GQM models were trained via Limited-memory Broyden–Fletcher–Goldfarb–Shanno (L-BFGS) [68] with a learning rate of 1 for a maximum of 1000 iterations. DNNs were trained in two stages: first via AdamW [69] until there was not a decrease in loss after 10 consecutive epochs or 200 max epochs (whichever was achieved first). We used a learning rate of 0.001 and a weight decay of 0.01 for all models except the vanilla model, for which a learning rate of 0.01 and a weight decay of 0.1 led to more stable models. Second, the core was held fixed, and each neuron’s readout was trained individually with L-BFGS (learning rate of 1, maximum of 1000 iterations). To assess reliability, the core was trained with 10 different initialization seeds.

All models trained on the macaque V1 data were trained to minimize a per-spike mean square error (MSE):

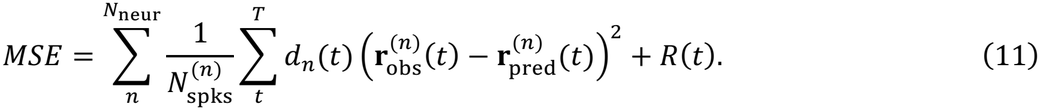

GLM and GQM models were fit with L-BFGS using the same training parameters as for the simulated data. DNN models were likewise trained with AdamW, followed by L-BFGS fitting of the individual readouts. We fit 12 models with different initialization seeds.

#### Measuring model performance

To measure the performance of a model we compute the predictive power as the fraction of explainable variance explained for the test data set [27, 64]. Given a neuron’s predicted response **r**_pred_(*t*), and the observed average response across repeated trials **r**_obs_(*t*), we compute the residual sum of squares (RSS) between the two responses,

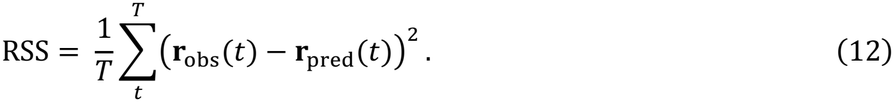

To account for a cell’s variability in response across trials we then compare the residual sum of squares to the total variance and the variance explained computed as so: given a neuron’s observed spike count *r_i_*(*t*) at trial *i* and time point *t,* the explainable variance is computed by subtracting the noise variance, 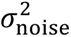, from the total variance Var_total_.

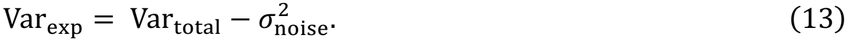

Where the total variance is computed as the variance across time of the average response across repeated trials,

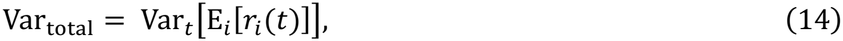

And the noise variance is computed as the variance of a neuron’s responses across repeated trials, then averaged over all time,

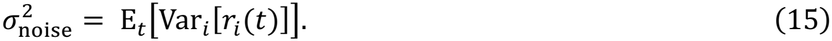

Thus, the predictive power is expressed as,

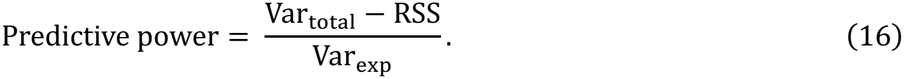

When comparing model performances, for example our interpretable model and the vanilla model, we compare the difference in deep model predictive power to the predictive power of the GQM model for each neuron. This gives a relative performance to how much the model increased in its performance from the GQM model.

### Computational barcodes

We define a neuron’s computational barcode as its weights in the DNN readout. For neuron *n*, the readout weights are 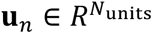, where *N*_units_ is the number of units providing input to the readout. *N*_units_ is 40 for the interpretable model trained on simulated data, 32 for the vanilla model (whose readout takes input only from the last level) and 62 for the interpretable model trained on macaque V1 data. We normalize each barcode to unit length,

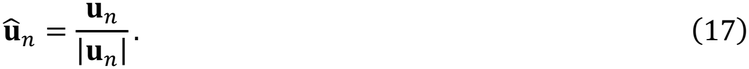

Normalization is necessary because the overall magnitude of a barcode scales with firing rate, which we assume is not relevant to the computation being represented. The neuron population of barcodes forms a matrix 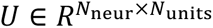.

### Supervised dimensionality reduction

We used the computationally distinct cell groups in the simulated data to derive a three-dimensional (3-D) linear space of barcodes. We considered three binary classifications: layer 4 versus layer 2/3, layer 4 excitatory versus inhibitory, and layer 2/3 excitatory versus inhibitory. For each, we fit logistic regression with 5-fold cross-validation, using an L2 penalty, the L-BFGS solver, and a maximum of 5,000 iterations. We averaged the five resulting direction vectors to obtain a single direction for each classification. We then orthogonalized the three directions by Gram–Schmidt and projected each barcode onto this basis.

### Unsupervised dimensionality reduction

To visualize barcode geometry, we developed an unsupervised pipeline that emphasizes the barcode dimensions most pertinent to the computational markers of the population and projects the barcodes linearly into a lower-dimensional space. We first applied Uniform Manifold Approximation and Projection (UMAP) [43] to *U*, with a minimum distance of 0.1, 100 nearest neighbors, and a cosine distance metric. This yields an embedding 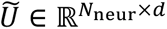, where the user-specified dimensionality *d* is less than *N*_units_. Because UMAP is nonlinear and therefore difficult to interpret, we then used linear regression to learn a mapping from Ũ back to *U*, giving coefficients 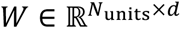. We orthogonalized *W* by Gram–Schmidt to obtain *Ŵ* and projected the original barcodes linearly to *d*-dimensions:

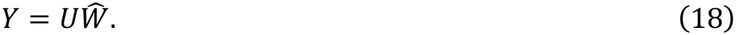

The projection 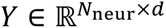 preserves some of the distinctions found by UMAP while being linearly interpretable. To assess robustness, we repeated UMAP with 10 initialization seeds for each model.

### Cell group distinction accuracy

In both the full barcode space and the unsupervised low-dimensional space, we used logistic regression to find the directions that best separate the computational classes, with the same 5-fold procedure and settings as in “supervised dimensionality reduction”. For each fold, we quantified accuracy as the fraction of cells classified correctly. Because the classes are imbalanced (a 4:1 ratio of excitatory to inhibitory cells), we also computed the relative accuracy:

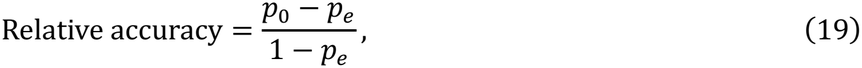

where *p*_0_ is the observed accuracy and *p_e_* is the highest expected accuracy. *p_e_* is 0.55 for layer 4 versus layer 2/3, 0.76 for layer 4 excitatory versus inhibitory and 0.77 for layer 2/3 excitatory versus inhibitory. We evaluated dimensionalities from 2 to 40, averaging accuracy for each model over the 10 UMAP seeds.

### Phase distinction metric

For models trained on simulated data, we also quantified how well the unsupervised space captures phase. We used linear regression with 5-fold cross-validation to predict the sine and cosine of each cell’s measured phase. Using the predicted sine value *s_n_* and cosine value *c_n_* of neuron *n*, we computed the predicted phase:

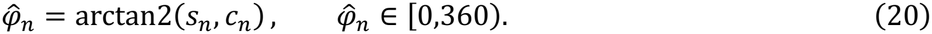

Here arctan2(*s*, *c*) is arctan(*s*/*c*) but uses the signs of both inputs to select the correct quadrant. We compared predicted and true phases by their circular difference:

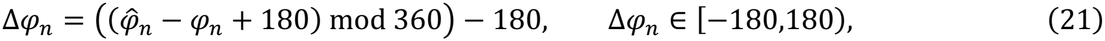

We report the mean absolute error over all cells. We evaluated dimensionalities from 2 to 40, averaging the error for each model over the 10 UMAP seeds.

### Geometric consistency of the 3-D space

Because the macaque V1 data have no ground-truth computational classes, we assessed the robustness of the 3-D unsupervised space by the consistency of its geometry across model initializations. For each model, we computed the Euclidean distances between all unique pairs of neurons in the 3-D space. We then correlated these sets of distances between models, giving a 12×12 correlation matrix.

### Macaque V1 barcode direction

We did not use principal component analysis (PCA) on barcodes from models trained on simulated data because of their uneven distribution. However, for the macaque V1 data, due to the lack of ground truth labels, we used PCA to assess dominant patterns in the barcodes. The direction shown in the 3-D unsupervised space (Fig. 7D), that captures differences in computational hierarchy, is the first principal component of the original 62-D barcodes, projected into the unsupervised 3-D space.

### Computational tools and libraries

For this study we used *Pytorch*, *numpy*, *scikit-learn*, *matplotlib*, *seaborn*, *VS code*, and *Jupyter Notebooks*. AI agents were used to help with post-hoc data analysis, figure editing, and writing.

## Reference

1. Cadena SA, Denfield GH, Walker EY, Gatys LA, Tolias AS, Bethge M, et al. Deep convolutional models improve predictions of macaque V1 responses to natural images. PLoS Comput Biol. 2019;15(4):e1006897. Epub 20190423. doi: 10.1371/journal.pcbi.1006897. PubMed PMID: 31013278; PubMed Central PMCID: PMCPMC6499433.

2. Kindel WF, Christensen ED, Zylberberg J. Using deep learning to probe the neural code for images in primary visual cortex. J Vis. 2019;19(4):29. doi: 10.1167/19.4.29. PubMed PMID: 31026016; PubMed Central PMCID: PMCPMC6485988.

3. Klindt D, Ecker AS, Thomas E, Bethge M. Neural system identification for large populations separating “what” and “where”. NeurIPS. 2017.

4. Wang EY, Fahey PG, Ding Z, Papadopoulos S, Ponder K, Weis MA, et al. Foundation model of neural activity predicts response to new stimulus types. Nature. 2025;640(8058):470–7. doi: 10.1038/s41586-025-08829-y.

5. Cowley BR, Stan PL, Pillow JW, Smith MA. Compact deep neural network models of the visual cortex. Nature. 2026;652(8111):947–54. Epub 20260225. doi: 10.1038/s41586-026-10150-1. PubMed PMID: 41741656; PubMed Central PMCID: PMCPMC13359075.

6. Sinz F, Ecker AS, Fahey P, Walker E, Covos E, Froudarakis E, et al. Stimulus domain transfer in recurrent models for large scale cortical population prediction on video. NeurIPS. 2018.

7. Xu A, Hou Y, Niell CM, Beyeler M. Multimodal Deep Learning Model Unveils Behavioral Dynamics of V1 Activity in Freely Moving Mice. bioRxiv. 2023. Epub 20230530. doi: 10.1101/2023.05.30.542912. PubMed PMID: 37398256; PubMed Central PMCID: PMCPMC10312557.

8. Shapley R. Linear and nonlinear systems analysis of the visual system: why does it seem so linear? A review dedicated to the memory of Henk Spekreijse. Vision Res. 2009;49(9):907–21. Epub 20081108. doi: 10.1016/j.visres.2008.09.026. PubMed PMID: 18940193; PubMed Central PMCID: PMCPMC2705991.

9. Carandini M, Demb JB, Mante V, Tolhurst DJ, Dan Y, Olshausen BA, et al. Do we know what the early visual system does? J Neurosci. 2005;25(46):10577–97. doi: 10.1523/jneurosci.3726-05.2005. PubMed PMID: 16291931; PubMed Central PMCID: PMCPMC6725861.

10. Adelson EH, Bergen JR. Spatiotemporal energy models for the perception of motion. J Opt Soc Am A. 1985;2(2):284–99. doi: 10.1364/josaa.2.000284. PubMed PMID: 3973762.

11. Pasupathy A, Connor CE. Shape representation in area V4: position-specific tuning for boundary conformation. J Neurophysiol. 2001;86(5):2505–19. doi: 10.1152/jn.2001.86.5.2505. PubMed PMID: 11698538.

12. Jarvers C, Neumann H. Teaching deep networks to see shape: Lessons from a simplified visual world. PLoS Comput Biol. 2024;20(11):e1012019. Epub 20241111. doi: 10.1371/journal.pcbi.1012019. PubMed PMID: 39527647; PubMed Central PMCID: PMCPMC11581402.

13. DiCarlo JJ, Zoccolan D, Rust NC. How does the brain solve visual object recognition? Neuron. 2012;73(3):415–34. doi: 10.1016/j.neuron.2012.01.010. PubMed PMID: 22325196; PubMed Central PMCID: PMCPMC3306444.

14. Walker EY, Sinz FH, Cobos E, Muhammad T, Froudarakis E, Fahey PG, et al. Inception loops discover what excites neurons most using deep predictive models. Nat Neurosci. 2019;22(12):2060–5. Epub 20191104. doi: 10.1038/s41593-019-0517-x. PubMed PMID: 31686023.

15. Fu J, Pierzchlewicz PA, Willeke KF, Bashiri M, Muhammad T, Diamantaki M, et al. Heterogeneous orientation tuning in the primary visual cortex of mice diverges from Gabor-like receptive fields in primates. Cell Rep. 2024;43(8):114639. Epub 20240819. doi: 10.1016/j.celrep.2024.114639. PubMed PMID: 39167488; PubMed Central PMCID: PMCPMC11463840.

16. Fu J, Shrinivasan S, Baroni L, Ding Z, Fahey PG, Pierzchlewicz PA, et al. Statistics of natural scenes shape contextual modulation in the visual cortex. Neuron. 2026;114(13):2473–86.e9. doi: 10.1016/j.neuron.2026.02.022.

17. Keshishian M, Akbari H, Khalighinejad B, Herrero JL, Mehta AD, Mesgarani N. Estimating and interpreting nonlinear receptive field of sensory neural responses with deep neural network models. eLife. 2020;9:e53445. doi: 10.7554/eLife.53445.

18. Bashiri M, Baroni L, Antolík J, Sinz FH. Learning and aligning single-neuron invariance manifolds in visual cortex. ICLR. 2025.

19. Ponce CR, Xiao W, Schade PF, Hartmann TS, Kreiman G, Livingstone MS. Evolving Images for Visual Neurons Using a Deep Generative Network Reveals Coding Principles and Neuronal Preferences. Cell. 2019;177(4):999–1009.e10. doi: 10.1016/j.cell.2019.04.005. PubMed PMID: 31051108; PubMed Central PMCID: PMCPMC6718199.

20. Pospisil DA, Pasupathy A, Bair W. ’Artiphysiology’ reveals V4-like shape tuning in a deep network trained for image classification. eLife. 2018;7:e38242, doi: 10.7554/eLife.38242.

21. Rust NC, Schwartz O, Movshon JA, Simoncelli EP. Spatiotemporal elements of macaque v1 receptive fields. Neuron. 2005;46(6):945–56. doi: 10.1016/j.neuron.2005.05.021. PubMed PMID: 15953422.

22. Fournier J, Monier C, Pananceau M, Frégnac Y. Adaptation of the simple or complex nature of V1 receptive fields to visual statistics. Nature Neuroscience. 2011;14(8):1053–60. doi: 10.1038/nn.2861.

23. Wissig SC, Kohn A. The influence of surround suppression on adaptation effects in primary visual cortex. J Neurophysiol. 2012;107(12):3370–84. Epub 20120314. doi: 10.1152/jn.00739.2011. PubMed PMID: 22423001; PubMed Central PMCID: PMCPMC3378411.

24. Burg MF, Cadena SA, Denfield GH, Walker EY, Tolias AS, Bethge M, et al. Learning divisive normalization in primary visual cortex. PLOS Computational Biology. 2021;17(6):e1009028. doi: 10.1371/journal.pcbi.1009028.

25. Moskovitz TH, Roy NA, Pillow JW. A comparison of deep learning and linear-nonlinear cascade approaches to neural encoding. bioRxiv. 2018:463422. doi: 10.1101/463422.

26. Wingert JC, Parida S, Norman-Haignere SV, David SV. Convolutional neural network models describe the encoding subspace of local circuits in auditory cortex. Nature Neuroscience. 2026;29(4):876–87. doi: 10.1038/s41593-026-02216-0.

27. Cadena SA, Willeke KF, Restivo K, Denfield G, Sinz FH, Bethge M, et al. Diverse task-driven modeling of macaque V4 reveals functional specialization towards semantic tasks. PLoS Comput Biol. 2024;20(5):e1012056. Epub 20240523. doi: 10.1371/journal.pcbi.1012056. PubMed PMID: 38781156; PubMed Central PMCID: PMCPMC11115319.

28. Yamins DL, Hong H, Cadieu CF, Solomon EA, Seibert D, DiCarlo JJ. Performance-optimized hierarchical models predict neural responses in higher visual cortex. Proc Natl Acad Sci U S A. 2014;111(23):8619–24. Epub 20140508. doi: 10.1073/pnas.1403112111. PubMed PMID: 24812127; PubMed Central PMCID: PMCPMC4060707.

29. Butts DA. Data-Driven Approaches to Understanding Visual Neuron Activity. Annu Rev Vis Sci. 2019;5:451–77. Epub 20190806. doi: 10.1146/annurev-vision-091718-014731. PubMed PMID: 31386605.

30. Ustyuzhaninov I, Cadena SA, Froudarakis E, Fahey PG, Walker EY, Cobos E, et al. Rotation-invariant clustering of neuronal responses in primary visual cortex. International Conference on Learning Representations; 2020.

31. Ustyuzhaninov I, Burg MF, Cadena SA, Fu J, Muhammad T, Ponder K, et al. Digital twin reveals combinatorial code of non-linear computations in the mouse primary visual cortex. bioRxiv. 2022:2022.02.10.479884. doi: 10.1101/2022.02.10.479884.

32. Nellen NS, Turishcheva P, Vystrčilová M, Sridhar S, Gollisch T, Tolias AS, et al. Learning to cluster neuronal function. ArXiv. 2025. Epub 20250603. PubMed PMID: 40503014; PubMed Central PMCID: PMCPMC12155019.

33. Turishcheva P, Burg M, Sinz FH, Ecker A. Reproducibility of predictive networks for mouse visual cortex. arXiv2024.

34. Rózsa T, Cagnol R, Antolík J. Iso-orientation bias of layer 2/3 connections unifies spontaneous, visually and optogenetically driven V1 dynamics. Nat Commun. 2026;17(1). Epub 20260121. doi: 10.1038/s41467-026-68578-y. PubMed PMID: 41565635; PubMed Central PMCID: PMCPMC12923880.

35. Antolík J, Cagnol R, Rózsa T, Monier C, Frégnac Y, Davison AP. A comprehensive data-driven model of cat primary visual cortex. PLoS Comput Biol. 2024;20(8):e1012342. Epub 20240821. doi: 10.1371/journal.pcbi.1012342. PubMed PMID: 39167628; PubMed Central PMCID: PMCPMC11371232.

36. Taylor MM, Contreras D, Destexhe A, Frégnac Y, Antolik J. An Anatomically Constrained Model of V1 Simple Cells Predicts the Coexistence of Push-Pull and Broad Inhibition. J Neurosci. 2021;41(37):7797–812. Epub 20210728. doi: 10.1523/jneurosci.0928-20.2021. PubMed PMID: 34321313; PubMed Central PMCID: PMCPMC8445056.

37. Niell CM, Stryker MP. Highly selective receptive fields in mouse visual cortex. J Neurosci. 2008;28(30):7520–36. doi: 10.1523/jneurosci.0623-08.2008. PubMed PMID: 18650330; PubMed Central PMCID: PMCPMC3040721.

38. Shi Q, Gupta P, Boukhvalova AK, Singer JH, Butts DA. Functional characterization of retinal ganglion cells using tailored nonlinear modeling. Sci Rep. 2019;9(1):8713. Epub 20190618. doi: 10.1038/s41598-019-45048-8. PubMed PMID: 31213620; PubMed Central PMCID: PMCPMC6581951.

39. Bae JA, Baptiste M, Baptiste MR, Bishop CA, Bodor AL, Brittain D, et al. Functional connectomics spanning multiple areas of mouse visual cortex. Nature. 2025;640(8058):435–47. doi: 10.1038/s41586-025-08790-w.

40. Zhang Y, Lee TS, Li M, Liu F, Tang S. Convolutional neural network models of V1 responses to complex patterns. J Comput Neurosci. 2019;46(1):33–54. Epub 20180605. doi: 10.1007/s10827-018-0687-7. PubMed PMID: 29869761.

41. Eccles JC, Fatt P, Koketsu K. Cholinergic and inhibitory synapses in a pathway from motor-axon collaterals to motoneurones. J Physiol. 1954;126(3):524–62. doi: 10.1113/jphysiol.1954.sp005226. PubMed PMID: 13222354; PubMed Central PMCID: PMCPMC1365877.

42. Ecker AS, Sinz FH, Froudarakis E, Fahey PG, Cadena SA, Walker EY, et al. A rotation-equivariant convolutional neural network model of primary visual cortex. ArXiv. 2018;abs/1809.10504.

43. McInnes L, Healy J, Melville J. UMAP: Uniform Manifold Approximation and Projection for Dimension Reduction. arXiv. 2020.

44. Dyballa L, Field GD, Stryker MP, Zucker SW. Functional organization and natural scene responses across mouse visual cortical areas revealed with encoding manifolds. PLOS ONE. 2026;21(9):e0356243. doi: 10.1371/journal.pone.0356243.

45. Russakovsky O, Deng J, Su H, Krause J, Satheesh S, Ma S, et al. ImageNet Large Scale Visual Recognition Challenge. International Journal of Computer Vision. 2015;115(3):211–52. doi: 10.1007/s11263-015-0816-y.

46. Parthasarathy N, Hénaff OJ, Simoncelli EP. Layerwise complexity-matched learning yields an improved model of cortical area V2. ArXiv. 2024. Epub 20240718. PubMed PMID: 39070038; PubMed Central PMCID: PMCPMC11275700.

47. Bashivan P, Kar K, DiCarlo JJ. Neural population control via deep image synthesis. Science. 2019;364(6439). doi: 10.1126/science.aav9436. PubMed PMID: 31048462.

48. Dyballa L, Rudzite AM, Hoseini MS, Thapa M, Stryker MP, Field GD, et al. Population encoding of stimulus features along the visual hierarchy. Proc Natl Acad Sci U S A. 2024;121(4):e2317773121. Epub 20240116. doi: 10.1073/pnas.2317773121. PubMed PMID: 38227668; PubMed Central PMCID: PMCPMC10823231.

49. Yao S, Wang Q, Hirokawa KE, Ouellette B, Ahmed R, Bomben J, et al. A whole-brain monosynaptic input connectome to neuron classes in mouse visual cortex. Nat Neurosci. 2023;26(2):350–64. Epub 20221222. doi: 10.1038/s41593-022-01219-x. PubMed PMID: 36550293; PubMed Central PMCID: PMCPMC10039800.

50. Tasic B, Menon V, Nguyen TN, Kim TK, Jarsky T, Yao Z, et al. Adult mouse cortical cell taxonomy revealed by single cell transcriptomics. Nat Neurosci. 2016;19(2):335–46. Epub 20160104. doi: 10.1038/nn.4216. PubMed PMID: 26727548; PubMed Central PMCID: PMCPMC4985242.

51. Wei JR, Hao ZZ, Xu C, Huang M, Tang L, Xu N, et al. Identification of visual cortex cell types and species differences using single-cell RNA sequencing. Nat Commun. 2022;13(1):6902. Epub 20221112. doi: 10.1038/s41467-022-34590-1. PubMed PMID: 36371428; PubMed Central PMCID: PMCPMC9653448.

52. Beaulieu C, Colonnier M. Number of neurons in individual laminae of areas 3B, 4 gamma, and 6a alpha of the cat cerebral cortex: a comparison with major visual areas. J Comp Neurol. 1989;279(2):228–34. doi: 10.1002/cne.902790206. PubMed PMID: 2913067.

53. Beaulieu C, Kisvarday Z, Somogyi P, Cynader M, Cowey A. Quantitative Distribution of GABA-immunopositive and-immunonegative Neurons and Synapses in the Monkey Striate Cortex (Area 17). Cerebral Cortex. 1992;2(4):295–309. doi: 10.1093/cercor/2.4.295.

54. Markram H, Toledo-Rodriguez M, Wang Y, Gupta A, Silberberg G, Wu C. Interneurons of the neocortical inhibitory system. Nat Rev Neurosci. 2004;5(10):793–807. doi: 10.1038/nrn1519. PubMed PMID: 15378039.

55. Cai D, DeAngelis GC, Freeman RD. Spatiotemporal receptive field organization in the lateral geniculate nucleus of cats and kittens. J Neurophysiol. 1997;78(2):1045–61. doi: 10.1152/jn.1997.78.2.1045. PubMed PMID: 9307134.

56. Troyer TW, Krukowski AE, Priebe NJ, Miller KD. Contrast-invariant orientation tuning in cat visual cortex: thalamocortical input tuning and correlation-based intracortical connectivity. J Neurosci. 1998;18(15):5908–27. doi: 10.1523/jneurosci.18-15-05908.1998. PubMed PMID: 9671678; PubMed Central PMCID: PMCPMC6793055.

57. Buzás P, Kovács K, Ferecskó AS, Budd JM, Eysel UT, Kisvárday ZF. Model-based analysis of excitatory lateral connections in the visual cortex. J Comp Neurol. 2006;499(6):861–81. doi: 10.1002/cne.21134. PubMed PMID: 17072837.

58. Stepanyants A, Hirsch JA, Martinez LM, Kisvárday ZF, Ferecskó AS, Chklovskii DB. Local Potential Connectivity in Cat Primary Visual Cortex. Cerebral Cortex. 2008;18(1):13–28. doi: 10.1093/cercor/bhm027.

59. Budd JM, Kisvárday ZF. Local lateral connectivity of inhibitory clutch cells in layer 4 of cat visual cortex (area 17). Exp Brain Res. 2001;140(2):245–50. doi: 10.1007/s002210100817. PubMed PMID: 11521157.

60. Binzegger T, Douglas RJ, Martin KA. A quantitative map of the circuit of cat primary visual cortex. J Neurosci. 2004;24(39):8441–53. doi: 10.1523/jneurosci.1400-04.2004. PubMed PMID: 15456817; PubMed Central PMCID: PMCPMC6729898.

61. Monier C, Fournier J, Frégnac Y. In vitro and in vivo measures of evoked excitatory and inhibitory conductance dynamics in sensory cortices. J Neurosci Methods. 2008;169(2):323–65. Epub 20071122. doi: 10.1016/j.jneumeth.2007.11.008. PubMed PMID: 18215425.

62. McCormick DA, Connors BW, Lighthall JW, Prince DA. Comparative electrophysiology of pyramidal and sparsely spiny stellate neurons of the neocortex. J Neurophysiol. 1985;54(4):782–806. doi: 10.1152/jn.1985.54.4.782. PubMed PMID: 2999347.

63. Papaioannou J, White A. Maintained activity of lateral geniculate nucleus neurons as a function of background luminance. Exp Neurol. 1972;34(3):558–66. doi: 10.1016/0014-4886(72)90050-7. PubMed PMID: 4336771.

64. Sahani M, Linden JF. How Linear are Auditory Cortical Responses? NeurIPS. 2002.

65. Paninski L, Pillow JW, Simoncelli EP. Maximum likelihood estimation of a stochastic integrate- and-fire neural encoding model. Neural Comput. 2004;16(12):2533–61. doi: 10.1162/0899766042321797. PubMed PMID: 15516273.

66. Park IM, Pillow JW. Bayesian Spike-Triggered Covariance Analysis. NeurIPS. 2011.

67. McFarland JM, Cui Y, Butts DA. Inferring nonlinear neuronal computation based on physiologically plausible inputs. PLoS Comput Biol. 2013;9(7):e1003143. Epub 20130718. doi: 10.1371/journal.pcbi.1003143. PubMed PMID: 23874185; PubMed Central PMCID: PMCPMC3715434.

68. Liu DC, Nocedal J. On the limited memory BFGS method for large scale optimization. Mathematical Programming. 1989;45:503–28.

69. Loshchilov I, Hutter F. Decoupled Weight Decay Regularization. arXiv; 2019.

